# Alternative Splicing Rewires Mitochondrial Programs during CD8^+^ T Cell Exhaustion

**DOI:** 10.64898/2026.12.18.775304

**Authors:** Mayumi Mori, Taro Tsujimura, Takuya Yamamoto, Yo-ichi Nabeshima

**Affiliations:** Department of Aging Science and Medicine, Graduate School of Medicine, Kyoto University, Kyoto, Japan; Institute for the Advanced Study of Human Biology (WPI-ASHBi), Kyoto University, Kyoto, Japan; Center for iPS Cell Research and Application (CiRA), Kyoto University, Kyoto, Japan

## Abstract

Mitochondrial dysfunction is a defining feature of exhausted CD8^+^ T cells, yet how chronic stimulation remodels mitochondrial architecture remains poorly understood. Using active vitamin D as a perturbation model, we identify post-transcriptional alternative splicing as a previously underappreciated regulatory layer governing mitochondrial adaptation associated with T-cell exhaustion. Transcriptomic and bioenergetic profiling reveals that vitamin D reprograms pre-mRNA splicing machinery to drive isoform switching in nuclear-encoded mitochondrial genes, preserving cristae density and spare respiratory capacity. Benchmarking against public exhaustion and aging datasets confirms that alternative splicing of mitochondrial genes, transcription factors and splicing regulators represents a conserved modality of T-cell exhaustion. Mechanistically, active vitamin D promotes alternative exon usage of *Rxrb* gene, shifting from canonical *Rxrb1* to the alternative *Rxrb2* expression. Structural modeling predicts viable heterodimerization between vitamin D receptor (VDR) and both RXRβ isoforms. Functional knockdown experiments uncover a bifurcated axis: direct VDR activation governs mitochondrial mass expansion and cristae-associated gene expression, whereas *Rxrb2* cooperates with retinoic acid signaling to suppress PD-1. Together, our findings establish isoform switching as a modular mechanism to prevent T-cell exhaustion.

## Introduction

CD8^+^ T-cell exhaustion is characterized by sustained expression of inhibitory receptors, such as PD-1, and severe metabolic dysfunction during chronic viral infection and tumor progression (1–3). While the transcriptional and epigenetic networks governing exhaustion have been extensively delineated, mitochondrial ultrastructural degeneration—specifically the loss of cristae architecture and impaired spare respiratory capacity—remains a major metabolic bottleneck limiting T-cell persistence and cytotoxicity (3–6). How signaling pathways restore mitochondrial structural integrity while simultaneously suppressing immune checkpoints remains a central question in cellular immunometabolism.

Mitochondrial architecture is not merely a consequence of T-cell differentiation but a critical determinant of cellular fitness. Cristae, composed of the inner membranes, with their stems supported by the mitochondrial contact site and cristae organizing system (MICOS) complex, serve as the structural epicenters of oxidative phosphorylation, organizing the respiratory chain supercomplexes (7, 8). Disruption of cristae integrity is closely associated with the metabolic decline that accompanies CD8^+^ T-cell exhaustion (6, 9). Existing studies have focused primarily on the transcriptional regulation of mitochondrial biogenesis and metabolism (5, 10, 11), leaving unresolved how mitochondrial protein function and organelle architecture are dynamically diversified. Although the majority of mitochondrial proteins are encoded by the nuclear genome (12), the mechanisms that coordinately remodel these gene networks during chronic stimulation remain poorly understood.

Alternative splicing represents a potentially powerful mechanism for nucleus-to-mitochondrial regulatory axis. By generating distinct transcript and protein isoforms from a common genetic template, alternative splicing can modify protein structure, localization, stability, and molecular interactions, independently from transcript abundance (13, 14). Emerging studies have linked splicing regulation to immune cell activation (15) and differentiation (16), yet its contribution to mitochondrial homeostasis (17) during T-cell exhaustion remains largely unexplored. In particular, it is unknown whether exhaustion-associated mitochondrial dysfunction reflects coordinated isoform remodeling across nuclear-encoded mitochondrial genes and the regulatory networks that control them.

The active form of vitamin D (VD), 1α,25-dihydroxyvitamin D_3_, has attracted considerable attention as a modulator of T-cell function and exhaustion-associated phenotypes, including PD-1 expression and cytotoxicity (18, 19). However, previous studies have largely interpreted the effects of VD through the lens of conventional transcriptional mechanisms (20). Whether the classical signaling pathways via the vitamin D receptor (VDR) activation orchestrate broader post-transcriptional programs capable of reshaping mitochondrial architecture and its linkage to immune checkpoints has not been investigated.

Here, we demonstrate that alternative splicing is a major regulatory layer underlying mitochondrial adaptation during CD8^+^ T-cell exhaustion. Integrative analyses identify coordinated isoform changes across nuclear-encoded mitochondrial genes, transcription factors, and splicing regulators, conserved across independent datasets of T-cell exhaustion and aging. Functionally, these changes are associated with the preservation of mitochondrial cristae architecture and enhanced respiratory fitness. Mechanistically, we identify an alternative isoform switch in *Rxrb* as one example of this broader remodeling program associated with vitamin D signaling, uncovering dually divergent pathways that govern mitochondrial reprogramming and immune checkpoint regulation. Together, our findings position alternative splicing as a systems-level regulator of mitochondrial adaptation in exhausted T cells and reveal isoform remodeling as a previously underappreciated dimension of T-cell fate control.

## Results

### Active vitamin D treatment restricts CD8^+^ T-cell exhaustion

To investigate the impact of vitamin D receptor (VDR) activation on CD8^+^ T-cell dysfunction and differentiation under persistent antigen stimulation, we first examined the expression of the exhaustion marker PD-1 across successive cell divisions. Active vitamin D (VD; 1α,25-dihydroxyvitamin D_3_) treatment significantly reduced PD-1 mean fluorescence intensity (MFI) along with cell divisions (Divisions #1 towards #5) relative to untreated control (Ctrl) cells (**Fig. 1A**). The suppressive effect of vitamin D was little in early divisions but emerged evident through later generations, indicating that VD signaling restrains the acquisition of exhaustion-associated phenotypes during chronic stimulation.

**Figure 1.**
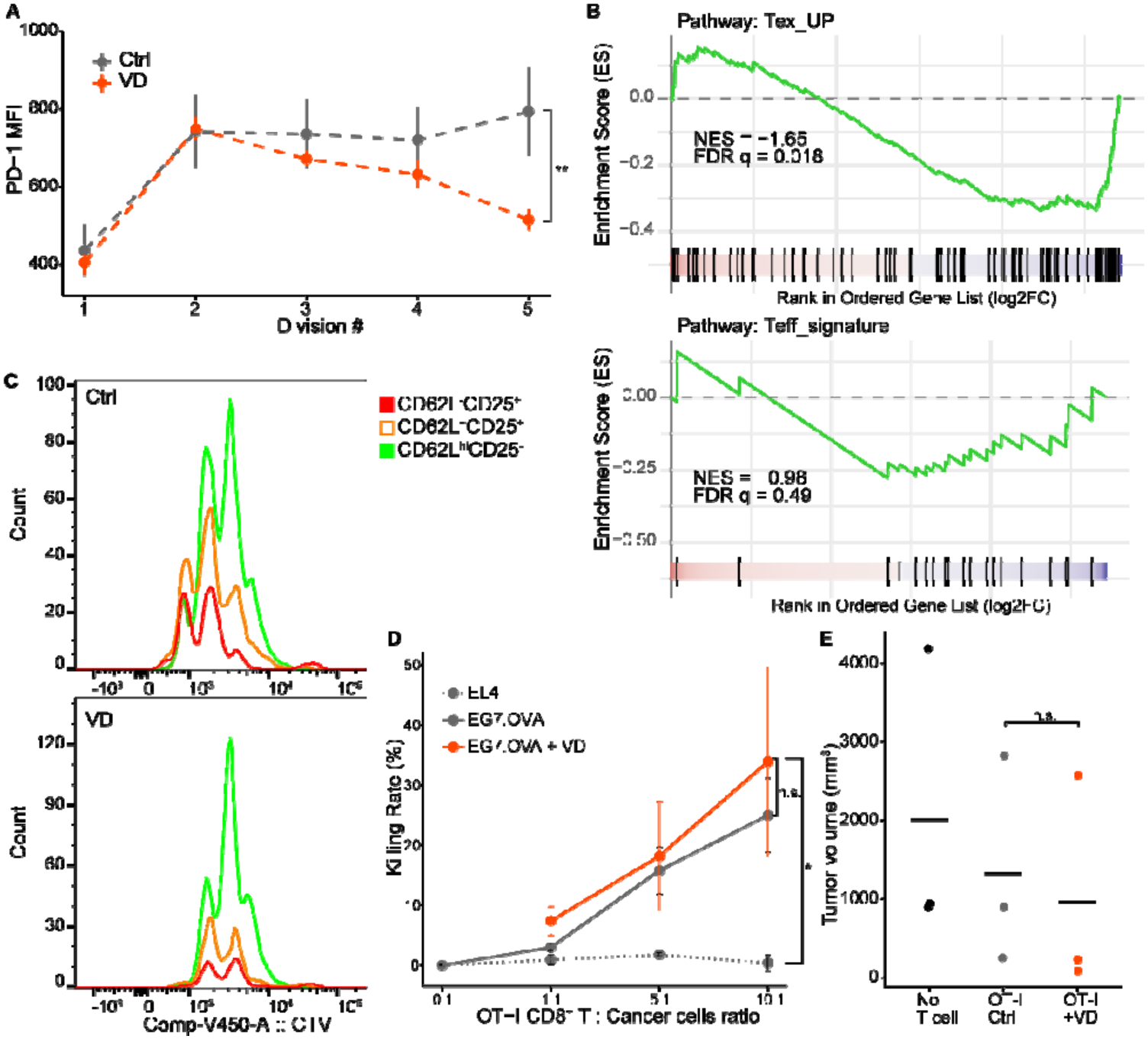
Suppression of CD8^+^ T-cell exhaustion signatures by active vitamin D without compromising antigen-specific cytotoxicity. **(A)** Surface expression of PD-1 (mean fluorescence intensity, MFI) tracked across individual cellular divisions (Divisions #1–5) in control (Ctrl, grey) and active vitamin D-treated (VD, orange) CD8^+^ T cells under persistent antigen stimulation. Data represent mean ± SEM (representing one of three independent experiments using *n* = 3 biological replicates; *p* < 0.01 by two-way ANOVA). **(B)** Gene set enrichment analysis (GSEA) plots of transcriptomic profiles from VD-treated versus control CD8^+^ T cells, showing significant negative enrichment for T-cell exhaustion (Tex_UP), with non-significant enrichment for the effector T-cell signature (Teff_signature). Normalized Enrichment Score (NES) and False Discovery Rate (FDR *q*) values are indicated. **(C)** Representative flow cytometry histogram overlays displaying CellTrace Violet (CTV) dilution profiles in Ctrl (top panels) and VD-treated (bottom panels). CD8^+^ T-cell subsets, gated on CD62L^-^CD25^+^ (red shaded), CD62L^hi^CD25^hi^ (orange line), and CD62L^hi^CD25^lo^ (green shaded) populations after persistent antigen exposure. **(D)** Cytotoxic killing assay *in vitro* showing the percentage of target cell lysis across indicated effector-to-target (OT-I CD8^+^ T : cancer cells) ratios. Target cells include antigen-negative EL4 cells (dotted grey line), antigen-positive EG7.OVA cells (solid grey line), and EG7.OVA cells co-cultured with VD-treated OT-I CD8^+^ T cells (solid orange line). Data represent mean ± SD (*n* = 3 biological replicates; n.s., non-significant between EG7.OVA and EG7.OVA + VD; * *p* < 0.05 versus EL4 control by two-way ANOVA with Tukey’s multiple comparisons test). **(E)** Anti-tumor activity of control and VD-treated OT-I CD8^+^ T cells *in vivo*. Wild-type Ly5.1 recipient mice were subcutaneously transplanted with EG7.OVA tumor cells and simultaneously administered intravenously with either no T cells (No T cell, black), control-treated OT-I CD8^+^ T cells (OT-I Ctrl, grey), or active VD-treated OT-I CD8^+^ T cells (OT-I +VD, orange). Tumor volumes (mm^3^) were measured 2 weeks post-transfer. Each dot represents an individual mouse, and horizontal bars indicate the mean (*n* = 3 mice per group; n.s., non-significant between OT-I Ctrl and OT-I +VD by one-way ANOVA). Data shown in panels A and C were obtained from male mice; the observed phenotypes were independently confirmed in female mice.

To further characterize these phenotypic changes at the transcriptomic level, we performed gene set enrichment analysis (GSEA) on VD-treated versus control CD8^+^ T cells. VD treatment resulted in a negative enrichment of gene signatures associated with T-cell exhaustion (Tex_UP), while the effector T-cell signature (Teff_signature) showed no significant change (**Fig. 1B**). These findings suggest that VD treatment selectively suppresses exhaustion and tissue-residency transcriptional programs without blunting core effector identity.

Because exhaustion and differentiation states are closely linked to proliferative history (21), we next assessed cell division dynamics using CellTrace Violet (CTV) dilution analysis. Persistent antigen stimulation generates heterogeneous populations distinguished by CD62L and CD25 expression (22). Analysis of CellTrace Violet (CTV) dilution profiles revealed altered division speed dynamics between Ctrl and VD-treated conditions across distinct phenotypically defined subsets, including CD62L CD25 , CD62L CD25 , and CD62L CD25 populations (**Fig. 1C**). These results indicate that VD treatment influences the kinetics of cell division without compromising the capacity to produce CD25^+^ effector cells during sustained antigen exposure.

We then asked whether the reduction in exhaustion-associated features and modification of division dynamics affected antigen-specific effector function. A cytotoxicity assay using EG7.OVA target cells demonstrated efficient antigen-dependent killing by OT-I CD8^+^ T cells in a dose-dependent manner (**Fig. 1D**). Crucially, despite exhibiting reduced proliferation and an extended S-phase (**fig. S1, A to D, and table S1**), VD-treated CD8^+^ T cells maintained cytotoxic competency comparable to control activated T cells in an *in vitro* tumor cell killing assay. This preserved effector function was confirmed in a physiological setting *in vivo*, where adoptive T-cell transfer using wild-type Ly5.1 recipient mice subcutaneously inoculated with EG7.OVA cells simultaneously infused with control or VD-pre-treated OT-I CD8^+^ T cells (**Fig. 1E**). These results indicate that VD-mediated metabolic reprogramming preserves essential effector functions while avoiding the rapid, terminal differentiation and replication fatigue characteristic of standard *in vitro* activation.

Collectively, these results demonstrate that VD treatment successfully limits CD8^+^ T-cell exhaustion programs and modulates division kinetics without compromising the antigen-specific cytotoxic killing capacity.

### Active vitamin D drives structural cristae remodeling and boosts mitochondrial bioenergetics

To investigate the impact of vitamin D signaling on mitochondrial dynamics during persistent antigen stimulation, we evaluated control (Ctrl) and active vitamin D (VD)-treated CD8^+^ T cells. Transmission electron microscopy (TEM) revealed that VD treatment induced profound mitochondrial ultrastructural remodeling, marked by increased cristae density and enhanced structural organization compared to control cells (**Fig. 2A**).

**Figure 2.**
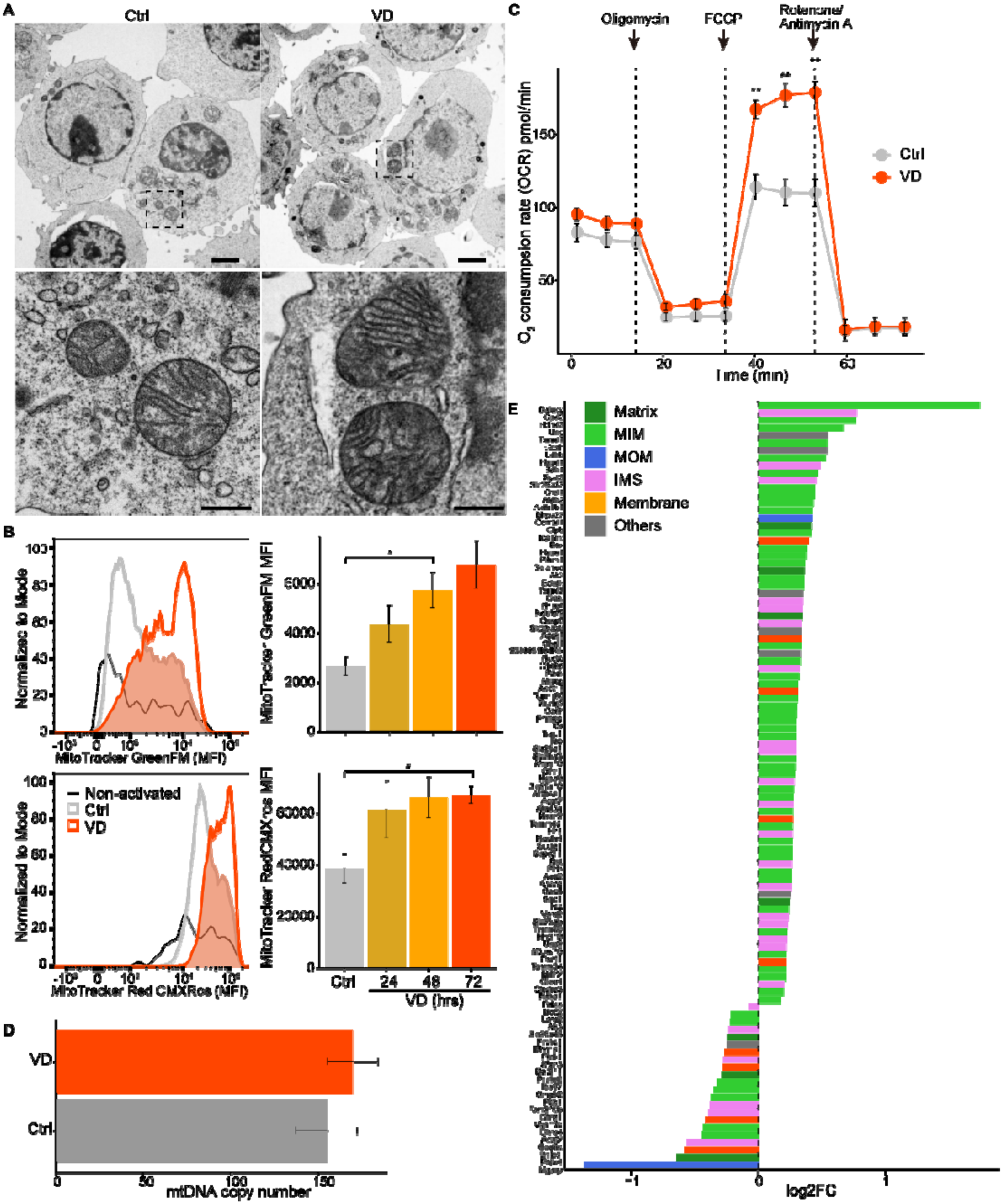
Cristae remodeling and enhanced mitochondrial respiratory capacity by active vitamin D without inducing mtDNA replication. **(A)** Representative transmission electron microscopy (TEM) images of control (Ctrl, left) and active vitamin D-treated (VD, right) CD8^+^ T cells following persistent antigen stimulation. Upper panels show whole-cell morphology (scale bar = 2 μm); lower panels show high-magnification zoomed-in insets (dashed boxes) highlighting mitochondrial ultrastructure and cristae density (scale bar = 500 nm). **(B)** Flow cytometric quantification of mitochondrial mass (MitoTracker Green FM) and active mitochondrial membrane potential (MitoTracker Red CMXRos) in non-activated (black outline), Ctrl (grey shaded), and VD-treated (orange shaded) CD8^+^ T cells. Left: Representative histogram overlays. Right: Quantification of mean fluorescence intensity (MFI) across different time points of VD treatment (24, 48, and 72 hours). Data represent mean ± SEM (*n* = 3 biological replicates; *: *p* < 0.05 by one-way ANOVA, followed by unpaired Welch’s *t*-test). **(C)** Oxygen consumption rate (OCR) of Ctrl (grey) and VD-treated (orange) CD8^+^ T cells measured by Seahorse XF analyzer during a Mito Stress Test with sequential injections of oligomycin, FCCP, and rotenone/antimycin A. Data represent mean ± SD (*n* = 3 biological replicates; **: *p* < 0.01 for spare respiratory capacity by paired Welch’s *t*-test). **(D)** Assessment of mitochondrial DNA (mtDNA) copy number calculated from whole-genome enzymatic methyl-sequencing (EM-seq) read coverage. Values represent total mitochondrial chromosome (ChrM) cytosine coverage (CHH + CHG + CpG) normalized to total nuclear reference genome (Ref) cytosine coverage (CHH + CHG +CpG). Data represent mean ± SD (*n* = 3 biological replicates; non-significant by paired Welch’s *t*-test). **(E** Diverging bar plot displaying differential gene expression (log_2_ fold change) of nuclear-encoded mitochondrial genes in VD-treated versus control CD8^+^ T cells, color-coded by sub-mitochondrial localization: Matrix (dark green), mitochondrial inner membrane (MIM, light green), mitochondrial outer membrane (MOM, blue), intermembrane space (IMS, pink), general membrane (yellow), and others (grey).

These structural changes seemed to reflect increased total mitochondrial mass and polarized membranes, assessed by flow cytometry with MitoTracker staining (**Fig. 2B**). These results indicate that VD signaling preferentially boosts membrane remodeling rather than solely expanding organelle number per cell.

Functional bioenergetic profiling using a Seahorse XF Mito Stress Test demonstrated that this structural and potential enhancement translates to superior metabolic capacity. Following sequential injections of metabolic inhibitors, VD-treated CD8^+^ T cells displayed significantly elevated oxygen consumption rates (OCR), specifically showing marked gains in spare respiratory capacity compared to controls (**Fig. 2C and sfig. 2, A and B**). Notably, this bioenergetic elevation occurred independently of mitochondrial genome replication; quantitative PCR analysis as well as whole genome sequencing analysis of the mitochondrial-to-nuclear DNA (mtDNA/nucDNA) ratio showed no significant change between control and VD-treated groups (**Fig. 2D and sfig. 2C**).

To elucidate the transcriptomic programs orchestrating this functional shift, we analyzed the expression of nuclear-encoded mitochondrial genes. Diverging bar plot analysis of log2 fold changes in VD-treated CD8^+^ T cells demonstrated enhanced expression across nuclear-encoded transcripts coding proteins localized predominantly to the mitochondrial matrix and inner membrane (**Fig. 2E**).

Collectively, these results demonstrate that VD signaling selectively optimizes mitochondrial respiratory capacity and cristae architecture in CD8^+^ T cells through transcriptional tuning of nuclear-encoded mitochondrial factors, independently of mtDNA replication.

### Alternative splicing associated with CD8^+^ T-cell exhaustion and aging

Since canonical RNA-sequencing analysis for differentially expressed genes (DEG; table S1 and sfig. 1, C and D) only represented the cell cycle skew but did not explain how VD signal transduction regulates CD8^+^ T-cell fate and mitochondrial remodeling, we evaluated the post-transcriptional landscape upon VD treatment. Active VD treatment profoundly altered the expression of genes encoding pre-mRNA splicing factors and RNA-binding proteins, with prominent subset-specific upregulation (**Fig. 3A**). These transcriptional changes suggested that VD signaling may exert broader post-transcriptional regulatory effects, including alternative splicing (23), beyond conventional gene expression control.

**Figure 3.**
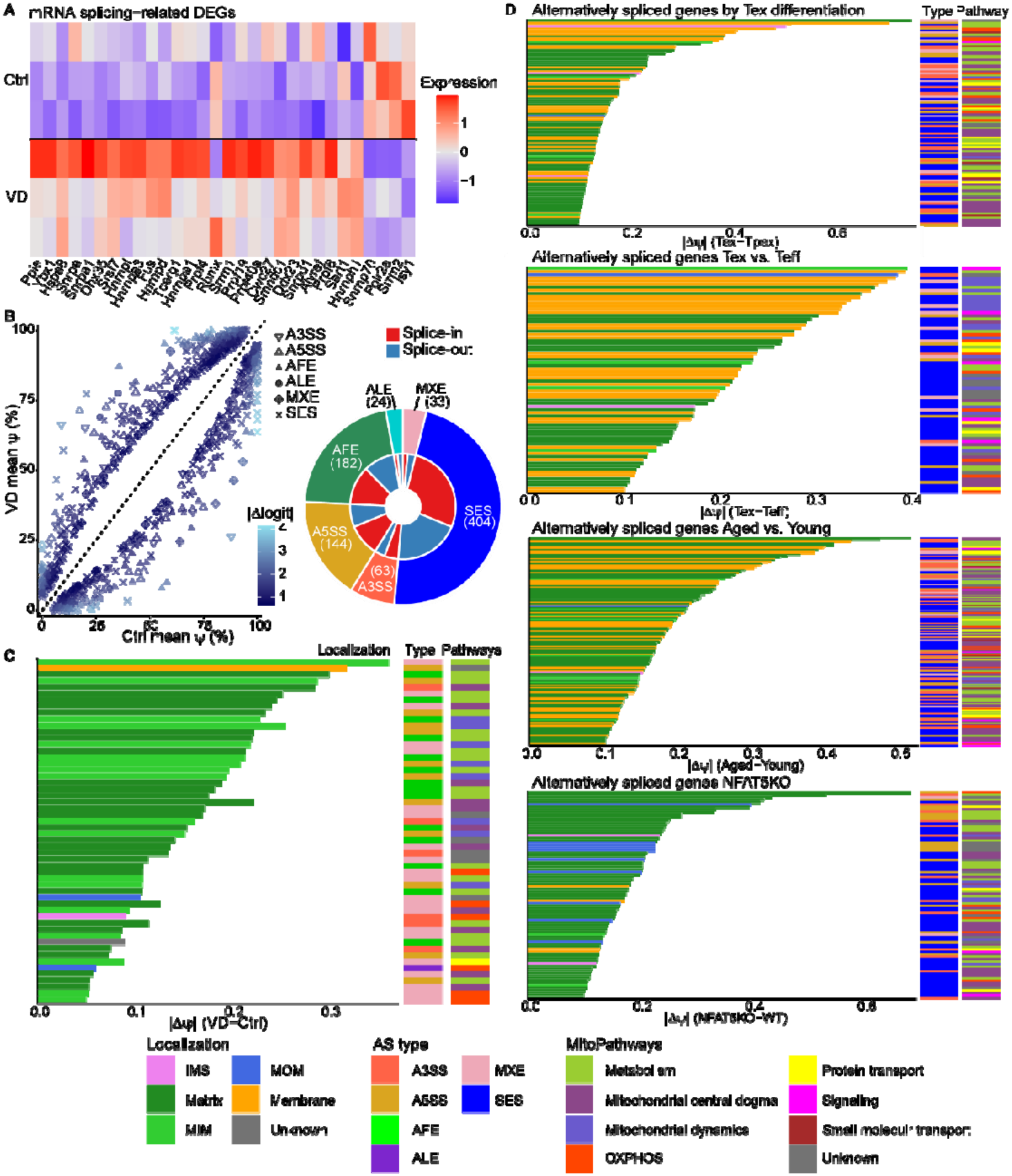
Alternative splicing of nuclear-encoded mitochondrial genes associated with CD8^+^ T-cell exhaustion and aging. **(A)** Heatmap displaying differentially expressed genes (DEGs) encoding pre-mRNA splicing factors and RNA-binding proteins in control (Ctrl, top) versus active vitamin D-treated (VD, bottom) CD8^+^ T cells following persistent antigen stimulation. The expression scale represents normalized *z*-scores (red, upregulated; blue, downregulated). **(B)** Global landscape and modality distribution of alternative splicing events induced by VD treatment in CD8^+^ T cells. **Left:** Scatter plot comparing baseline exon inclusion levels (Ctrl mean ψ, X-axis) against VD-treated inclusion levels (VD mean ψ, Y-axis). The dashed diagonal line represents y = x (unchanged splicing). Points above the diagonal represent increased inclusion (splice-in), while points below represent increased exclusion (splice-out). Point shapes indicate splicing event modalities (A3SS, alternative 3’ splice site; A5SS, alternative 5’ splice site; AFE, alternative first exon; ALE, alternative last exon; MXE, mutually exclusive exons; SES, skipped exons). Point shading indicates the magnitude of the log-odds ratio (|Δlogit|). **Right:** Nested donut chart quantifying the global splicing directionality and modality breakdown. The inner ring highlights the proportion of Splice-in (red) versus Splice-out (blue) events. The outer ring displays the total event count per alternative splicing modality: Skipped exons (SES, 404), alternative first exon (AFE, 182), alternative 5’ splice site (A5SS, 144), alternative 3’ splice site (A3SS, 63), mutually exclusive exons (MXE, 33), and alternative last exon (ALE, 24). **(C)** Quantitative landscape of alternative splicing in nuclear-encoded mitochondrial genes. The main bar plot illustrates the individual mitochondrial genes ordered by the absolute change in inclusion level (|Δψ|) between VD and Ctrl conditions. Bar fill colors indicate sub-mitochondrial localization (IMS, intermembrane space; matrix; MIM, mitochondrial inner membrane; MOM, mitochondrial outer membrane; membrane; unknown). Adjacent heatmaps annotate specific alternative splicing modalities (AS type) and functional mitochondrial pathways (MitoPathways: metabolism, mitochondrial central dogma, mitochondrial dynamics, OXPHOS, protein transport, signaling, small molecular transport, and unknown). **(D)** Conserved alternative splicing of nuclear-encoded mitochondrial genes across public benchmark datasets of T-cell exhaustion, exhaustion resistance, and physiological aging. Ranked |Δψ| plots depict splicing shifts across four distinct comparative contexts: terminal exhaustion differentiation (T_ex_ - T_pex_; pro-exhausting), terminal exhaustion versus effector differentiation (T_ex_ - T_eff_; pro-exhausting), physiological T-cell aging (Aged - Young; pro-aging/exhausting), and NFAT5 deficiency in tumor-infiltrating lymphocytes (NFAT5 - WT; unique anti-exhausting/exhaustion-resistant state). Side color bars annotate alternative splicing type (Type) and functional mitochondrial pathways (Pathway) as defined in (C).

Consistent with this notion, global alternative splicing analysis revealed extensive VD-dependent remodeling of transcript isoform usage across the CD8^+^ T-cell transcriptome (**Fig. 3B**). Quantification of baseline versus VD-treated percent spliced-in (PSI; ψ) values demonstrated broad shifts in exon inclusion levels (**Fig. 3B, left, sfig. 3A, and table S2**). Quantification of global directionality demonstrated a coordinated balance between exon inclusion (Splice-in) and exon exclusion (Splice-out) events across all modalities of alternative splicing: skipped exons (SES) constituted the predominant alternative splicing class (404 events), followed by alternative first exons (AFE, 182 events), alternative 5’ splice sites (A5SS, 144 events), alternative 3’ splice sites (A3SS, 63 events), mutually exclusive exons (MXE, 33 events), and alternative last exons (ALE, 24 events) (**Fig. 3B, right**). Interestingly, splicing regulators themselves, including the U1 splicing factor Snrnp70, were differentially spliced under VD signaling (**sFig. 3, B and C**). These findings indicate that VD treatment globally reshapes transcript architecture through coordinated regulation of distinct splicing mechanisms.

Given the fundamental role of metabolic and mitochondrial homeostasis in controlling CD8^+^ T-cell longevity and resistance to exhaustion, we focused specifically on nuclear-encoded mitochondrial genes. Ranking these genes by absolute change in inclusion level (|Δψ|) identified preferential alternative splicing remodeling in sub-mitochondrial compartments including the mitochondrial inner membrane (MIM) and matrix (**Fig. 3C**). Functional annotation of mitochondrial pathways (MitoPathways) revealed that VD-induced alternative splicing disproportionately impacted multiple aspects of mitochondrial biology, including oxidative phosphorylation (OXPHOS), mitochondrial central dogma, and organelle dynamics (**Fig. 3C**).

To determine whether this VD-regulated mitochondrial splicing program represents a conserved regulatory axis in T-cell physiology, we benchmarked these target events against public datasets spanning T-cell exhaustion (24, 25), resistance to exhaustion (26), and physiological aging (27). Although the affected genes were only partially overlapped (**tables S3 to S6**), features of the affected genes in terms of mitochondrial localization and relevant pathways of the coding proteins are shared among terminally exhausted versus progenitor exhausted T cells (T_ex_ - T_pex_), terminally exhausted versus effector T cells (T_ex_ - T_eff_), and physiological aging (Aged - Young) (**Fig. 3D**). These alternatively spliced genes included those coding membrane-associated proteins and proteins involved in protein/small molecule transport. Conversely, a conserved signature of alternatively spliced genes was shared between VD-treatment and NFAT5-deficient exhaustion-resistant tumor-infiltrating lymphocytes, particularly genes coding matrix-localized proteins associated with metabolism (**Fig. 3, C and D**).

Together, these results identify alternative splicing of nuclear-encoded mitochondrial genes as a consistent molecular feature of T-cell exhaustion and aging and suggest that VD treatment reprograms mitochondrial function, at least in part, through the coordinated control of RNA splicing.

### Alternative splicing of master regulator genes

To uncover the upstream regulatory mechanisms governing this post-transcriptional control, we systematically evaluated whether VD signaling targets transcription factors (TFs) and pre-mRNA splicing factors (SFs). Strikingly, numerous TFs exhibited substantial isoform switches, including *Rxrb*, *Satb1*, *Creb1*, *Lef1*, and *Irf7*, meaning that VD signaling distinctly modulates transcription factor architecture via isoform switching and changes in overall transcript abundance (**Fig. 4A**). Cross-comparison of differentially expressed genes (DEGs) and differentially alternatively spliced genes (DAS) demonstrated minimal overlap among TFs, highlighting a dissociation between transcriptional regulation and transcript isoform usage (**Fig. 4A, inset**).

**Figure 4.**
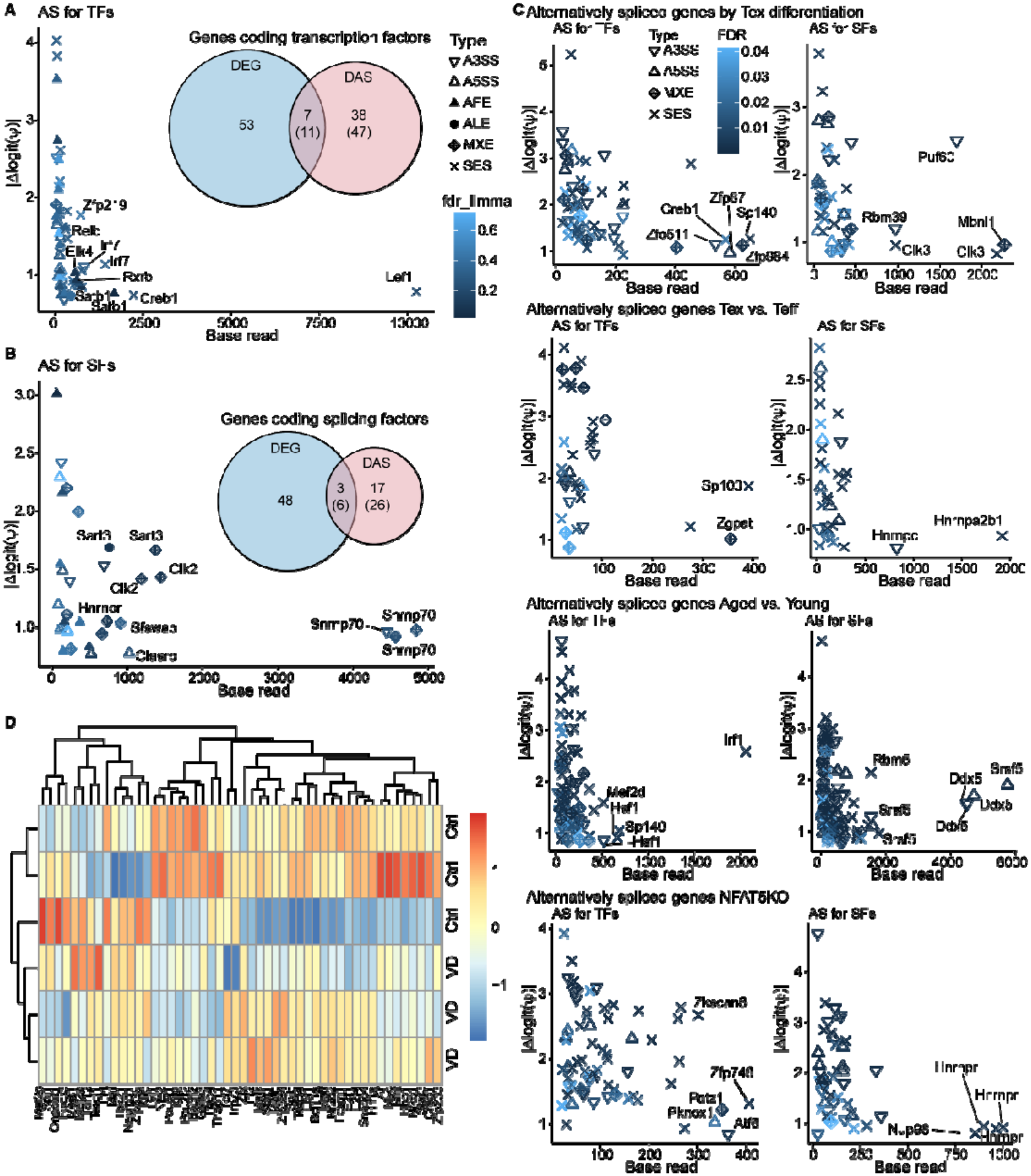
Alternative splicing of transcription and splicing factors. **(A)** Alternative splicing and differential expression of transcription factors following VD treatment. Scatter plot displaying alternative splicing magnitude (|Δlogit(ψ)|; absolute log-odds ratio of PSI) versus baseline gene expression abundance (Base read) for transcription factor (TF)-encoding genes (GO: 0003700) in VD-treated versus control CD8^+^ T cells. Point shapes denote splicing modalities (A3SS, alternative 3’ splice site; A5SS, alternative 5’ splice site; AFE, alternative first exon; ALE, alternative last exon; MXE, mutually exclusive exons; SES, skipped exon), and fill colors indicate statistical significance (fdr_limma). Genes are labeled if they meet either Base read>500 or fdr_limma<0.1. Inset: Venn diagram depicting the numerical distribution and overlap between differentially expressed genes (DEG, blue) and differentially alternatively spliced genes (DAS, pink) among TFs. **(B)** Alternative splicing and differential expression of splicing factors (GO: 0008380 and GO: 0000398) upon VD treatment. Scatter plot depicting |Δlogit(ψ)| versus Base read for splicing factor (SF)-encoding genes. Genes are labeled if they meet Base read>500. Inset: Venn diagram illustrating the overlaps of DEG and DAS among SFs. **(C)** Conserved alternative splicing of transcription and splicing factors across public T-cell exhaustion and aging datasets. Paired scatter plots (|Δlogit(ψ)| vs. Base read) displaying alternative splicing profiles of TFs (left column) and SFs (right column) across four public benchmark datasets, aligned in the same sequential order as Figure 3D: T_ex_ - T_pex_ (precursor to terminal exhaustion differentiation), T_ex_ - T_eff_ (terminal exhaustion versus effector differentiation), Aged - Young (physiological T-cell aging), and NFAT5KO - WT (NFAT5 deficiency in tumor-infiltrating lymphocytes). Point shapes indicate splicing type, and point fill colors denote statistical significance (FDR) analyzed by rMATS. Up to top 5 genes according to Base read are labeled. **(D)** VIPER analysis of transcription factor regulon activity. Hierarchical clustering heatmap displaying inferred protein activity of candidate transcription factors calculated via Virtual Inference of Protein-activity by Enriched Regulon (VIPER) analysis in control (Ctrl, top three rows) and active vitamin D-treated (VD, bottom three rows) CD8^+^ T cells. The color scale represents normalized enrichment scores (red, activated regulon; blue, repressed regulon). Note that no master transcription factors exhibited statistically significant overall regulon activity shifts, highlighting that VDR signaling operates primarily through alternative splicing/isoform switching rather than gross changes in canonical TF activity.

A similar pattern was observed among genes encoding components of the splicing machinery itself (**Fig. 4B**). Core and auxiliary splicing regulators, including *Sart3*, *Clk2*, *Hnrnpr*, *Sfswap*, *Clasrp*, and *Snrnp70*, underwent pronounced alternative splicing following VD treatment. As observed for TFs, the intersection between DEG and DAS categories remained relatively small (**Fig. 4B, inset**), suggesting that VD signaling reshapes the composition of the splicing regulatory network through isoform switching without alterations in baseline gene expression levels. These findings raise the possibility that VD signaling initiates a feed-forward regulatory mechanism whereby splicing regulators are themselves alternatively spliced, potentially amplifying downstream transcriptomic diversification.

To assess whether these observations reflect broader biological programs associated with T-cell dysfunction, we interrogated public datasets spanning terminal exhaustion (24, 25), physiological aging (27), and exhaustion resistance (**Fig. 4C**) (26). Notably, several regulators recurred across independent exhaustion-associated contexts, including TFs such as *Creb1*, *Mef2d*, and *Hsf1*, as well as SFs including *Hnrnpr*, *Rbm5*, and *Srsf5*. The repeated emergence of these factors across multiple models suggests that coordinated rewiring of transcriptional and splicing regulatory proteins through alternative splicing represents a conserved feature of T-cell exhaustion and aging.

Given that VDR activation drives widespread alternative splicing of master TFs, we next tested whether these isoform switches altered canonical TF network activity. We performed VIPER (Virtual Inference of Protein-activity by Enriched Regulon) analysis to quantify regulon activity based on DEGs across control and VD-treated CD8^+^ T cells (**Fig. 4D**). Surprisingly, although TFs within DEGs can form credible TF networks (**sfig. 4A**), hierarchical clustering of normalized enrichment scores revealed that no master transcription factors displayed statistically significant shifts in regulon activity (**table S7**). This apparent disconnect, along with only a few TF or SF genes altered in both expression and splicing (**sfig. 4B**), indicates that VD signaling does not operate through gross changes in conventional TF expression or activity but instead acts primarily by driving alternative splicing and functional isoform switching, which results in unconventional functional modulation in transcription factors.

Collectively, these results identified transcription factors and splicing factors as preferential targets of VD-dependent alternative splicing and demonstrated that isoform-level remodeling can occur in the absence of substantial changes in overall gene expression abundance or inferred regulon activity. Such selective transcript diversification provides a mechanistic framework through which VD signaling may fine-tune cellular state transitions during T-cell exhaustion without requiring large-scale rewiring of the canonical transcriptional programs.

### Rxrb isoform 2 as a target of active vitamin D

To define how VD signaling reprograms TF functional identity beyond canonical expression levels, we established a systematic computational and structural filtering pipeline to evaluate all differentially alternatively spliced (DAS) TF isoforms. Global classification of these DAS events revealed that 56.9% (33 events) preserved protein-coding capacity across both control and VD-induced isoforms, while 32.8% (19 events) generated truncated proteins or introduced premature termination codons (PTC, < 50% amino acid length), and 10.3% (6 events) produced non-coding transcripts (**Table 1**).

**Table 1.**
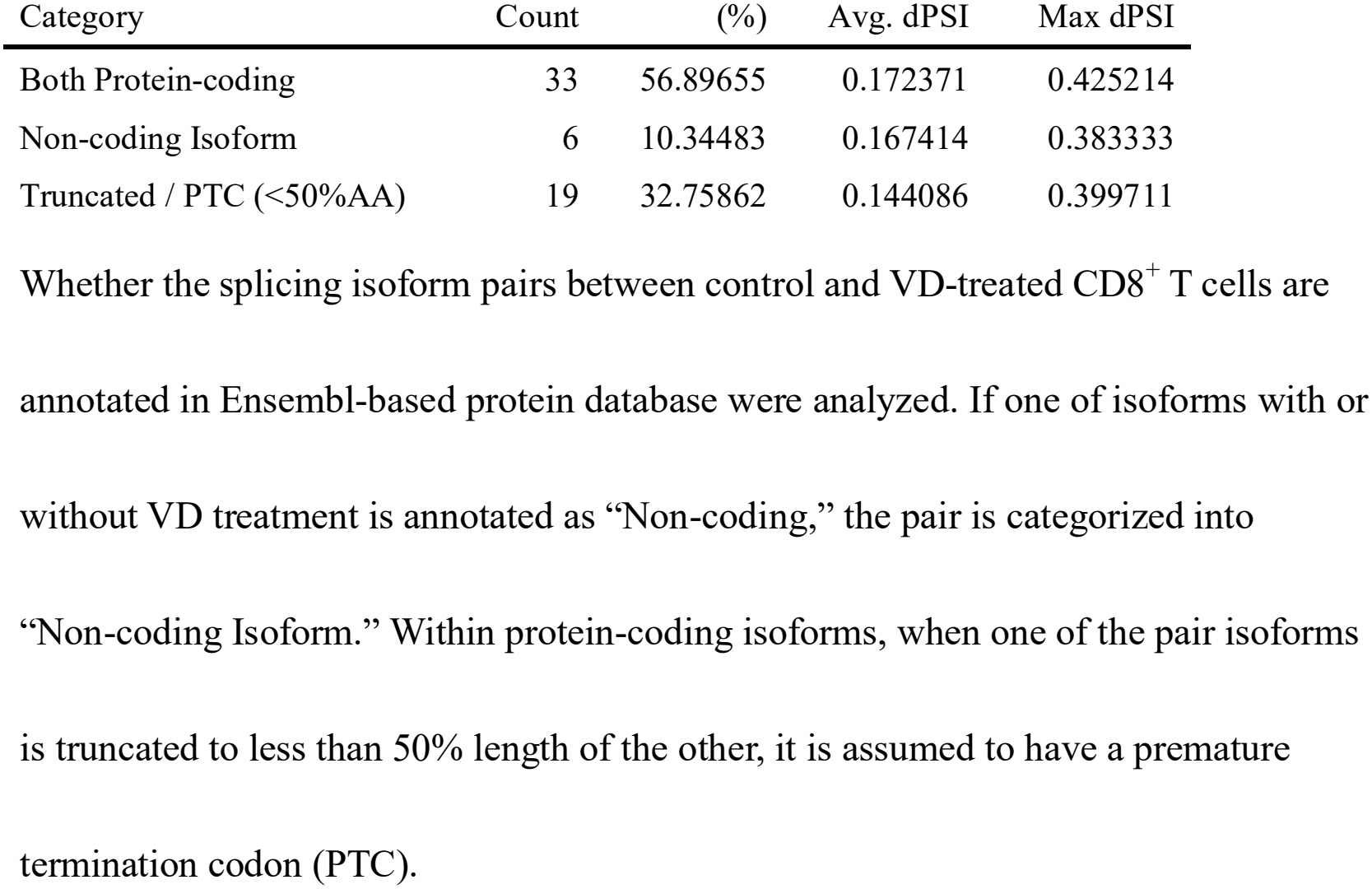
Summary of splicing isoform changes in genes coding transcription factors. Whether the splicing isoform pairs between control and VD-treated CD8^+^ T cells are annotated in Ensembl-based protein database were analyzed. If one of isoforms with or without VD treatment is annotated as “Non-coding,” the pair is categorized into “Non-coding Isoform.” Within protein-coding isoforms, when one of the pair isoforms is truncated to less than 50% length of the other, it is assumed to have a premature termination codon (PTC).

| Category | Count | (%) | Avg. dPSI | Max dPSI |
|---|---|---|---|---|
| Both Protein-coding | 33 | 56.89655 | 0.172371 | 0.425214 |
| Non-coding Isoform | 6 | 10.34483 | 0.167414 | 0.383333 |
| Truncated / PTC (<50%AA) | 19 | 32.75862 | 0.144086 | 0.399711 |

When only both protein-coding isoforms of TF genes are translated *in silico* for comparison (**table S8**), InterProScan (28, 29) domain mapping identified key perturbations within functional motifs, with 106 gained and 109 lost domains by VD treatment, across numerous protein-coding switches (**table S9**). In addition, subcellular localization predictions using DeepLoc 2.1 (30) suggested changes in cytoplasmic/nuclear localizing probabilities for *Rxrb*, *Irf2*, *Zbtb18*, and *Hsf1* (**table S10**). Cross-referencing statistical significance (**table S8**, fdr_limma, and **Fig. 4A**) with domain alteration patterns highlighted the retinoid X receptor beta gene (*Rxrb*) as the top-ranking target among nuclear hormone receptors (AFE_05933).

Motif analysis via MoLoTool (31) combined with public VDR chromatin immunoprecipitation sequencing (ChIP-seq) binding profiles from ChIP-Atlas (32) demonstrated direct VDR occupancy at the promoter and intronic regions within the *Rxrb* genomic locus (**Fig. 5A and table S11**).

**Figure 5.**
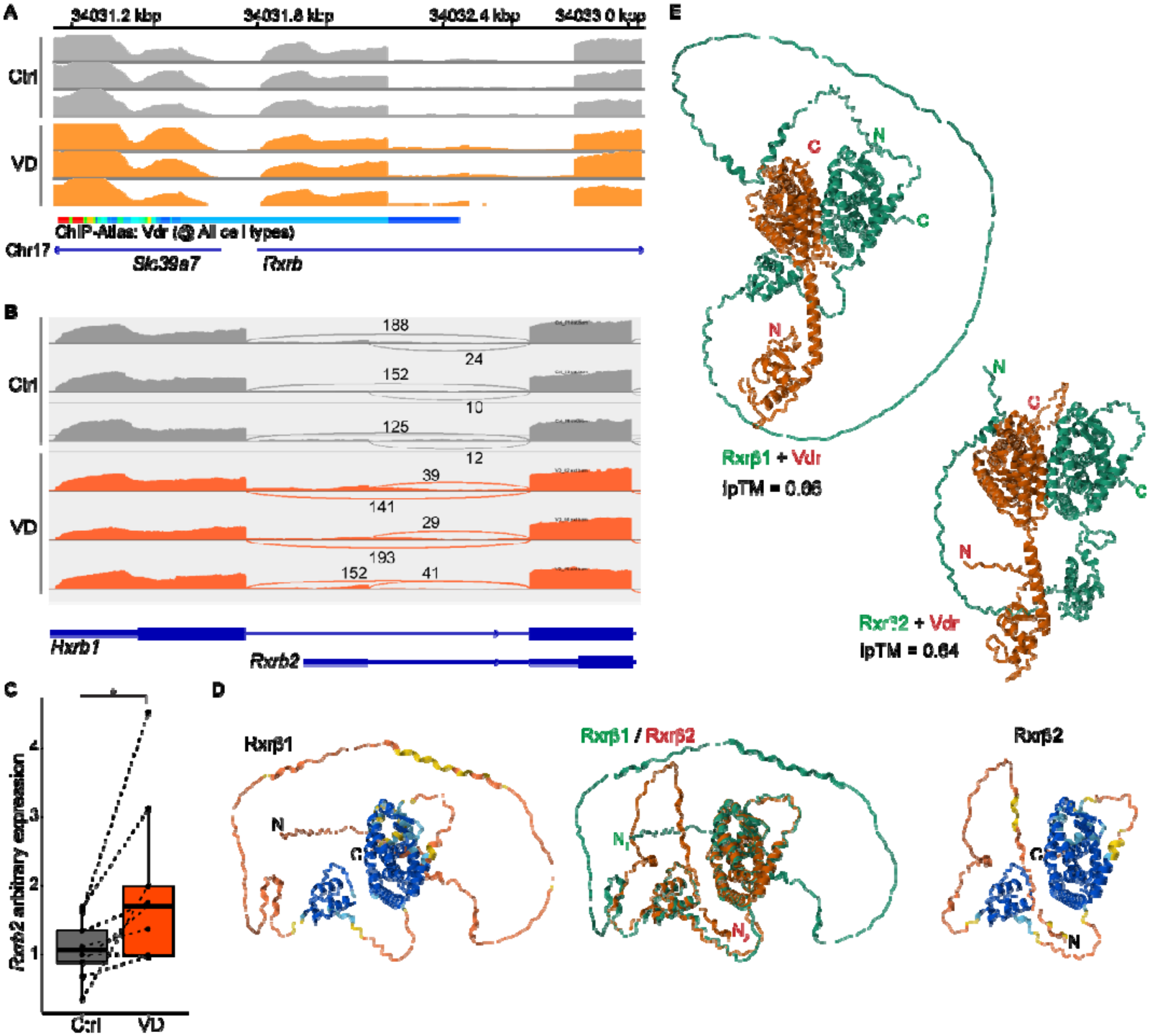
Structural isoform switching of RXRβ in CD8^+^ T cells associated with active vitamin D treatment. **(A)** Genomic layout and potential VDR occupancy at the *Rxrb* locus on chromosome 17 (Chr17:34,031.2–34,033.0 kbp). RNA-seq coverage tracks show read depth in control (Ctrl, grey) and active vitamin D-treated (VD, orange) CD8^+^ T cells. The bottom track displays public VDR chromatin immunoprecipitation sequencing (ChIP-seq) binding peaks from ChIP-Atlas, indicating direct VDR genomic occupancy at the *Rxrb* locus. **(B)** Sashimi plot of RNA-seq splice junctions spanning *Rxrb* transcript variants in Ctrl (grey) and VD-treated (orange) CD8^+^ T cells. Values over arcs denote junction-spanning read counts, illustrating the preferential induction of the alternative *Rxr2* transcript relative to canonical *Rxrb1* upon VD treatment. **(C)** Paired quantification of arbitrary *Rxrb2* transcript expression in Ctrl versus VD-treated CD8^+^ T cells (*n* = 6 independent paired experiments; connected dashed lines represent individual biological replicates; box plot displays median and interquartile range; *: *p* < 0.05 by two-tailed paired Welch’s *t*-test). **(D)** AlphaFold-predicted 3D protein structures of RXRβ monomer variants. Left: Canonical RXRβ1 monomer. Middle: Superimposition/structural alignment of RXRβ1 (green) and RXRβ2 (orange), highlighting *N*-terminal domain conformational variation. N_1_: *N*-terminus of Rxrb1, N_2_: *N*-terminus of Rxrb2. Right: Alternative RXRβ2 monomer. Ribbons are color-coded by per-residue model confidence (pLDDT score: blue, high confidence; red/orange, low confidence/disordered). **(E)** Multimer structural predictions of heterodimeric complexes between VDR (orange) and RXRβ variants (dark green) by AlphaFold3. Top: RXRβ1 + Vdr heterodimer complex (ipTM = 0.66). Bottom: RXRβ2 + Vdr heterodimer complex (ipTM = 0.64). Structural *N*- and *C*-termini are labeled for both interacting chains.

Given that RXRβ serves as one of the essential heterodimerization partners for VDR-mediated transcriptional control (33), we next investigated how isoform-specific shifts in *Rxrb* modulate downstream T-cell fate and metabolic fitness.

### Favoring *Rxrb2* isoform in active vitamin D-treated CD8^+^ T cells

Having established that transcription factors and splicing regulators are prominent targets of VD-dependent isoform remodeling, we next investigated the mechanistic basis of this regulation using *Rxrb*, one of the most strongly alternatively spliced transcription factor genes identified in our dataset.

Sashimi plot analysis of splice junction coverage confirmed that VD treatment drives alternative first exon usage, significantly shifting transcript abundance from the canonical *Rxrb* isoform Rxrβ1 to the alternative isoform Rxrβ2 (34) in CD8^+^ T cells (**Fig. 5B and sfig. 5A**). Quantitative assessment reproduced significant induction of the *Rxrb2* transcript following VD treatment across independent biological replicates and different primers (**Fig. 5C and sfig. 5B**).

Structural modeling can provide additional insights into how alternative splicing could generate different functional consequences (35). To evaluate the structural consequences of Rxrβ1-to-Rxrβ2 transition, we compared the predicted 3D protein structures found in AlphaFold Database (36–38). Monomer predictions revealed that while core DNA-binding (DBD) and ligand-binding domains (LBD) are preserved, the *N*-terminal exon switch in *Rxrb2* significantly reorganizes an intrinsically flexible *N*-terminal regulatory domain of Rxrβ2 (**Fig. 5D**). In addition to local *N*-terminal differences, multimer predictions suggested distinct overall heterodimer conformations. Whereas the canonical RXRβ1-VDR complex adopted a relatively bent architecture, the RXRβ2-VDR complex exhibited a more extended configuration while maintaining comparable interface confidence scores (**Fig. 5E and sfig. 5C**). These observations suggest that alternative first exon usage may influence the spatial organization of the VDR-RXRβ complex without disrupting heterodimer formation, potentially altering downstream co-regulator accessibility and transcriptional selectivity.

Together, these structural analyses indicate that VD treatment was associated with preferential induction of *Rxrb2* to form a structurally altered VDR–RXRβ co-receptor complex, contributing to the functional diversification of transcriptional responses during CD8^+^ T-cell exhaustion.

### Bifurcated regulation of immune checkpoint suppression and mitochondrial expansion

To define the precise functional dependencies of VDR-mediated T-cell remodeling, we evaluated the combinatorial effects of active vitamin D and retinoic acid (RA) derivatives, all-*trans* retinoic acid (ATRA) or 9-*cis* retinoic acid (9-cis RA), which are known ligands for RXRβ (39, 40). We observed a striking and statistically significant synergy between VD and RA derivatives in suppressing surface PD-1 expression during chronic activation (**Fig. 6A**). These findings suggest cooperative activity between vitamin D and retinoid signaling pathways in restraining exhaustion-associated checkpoint expression.

**Figure 6.**
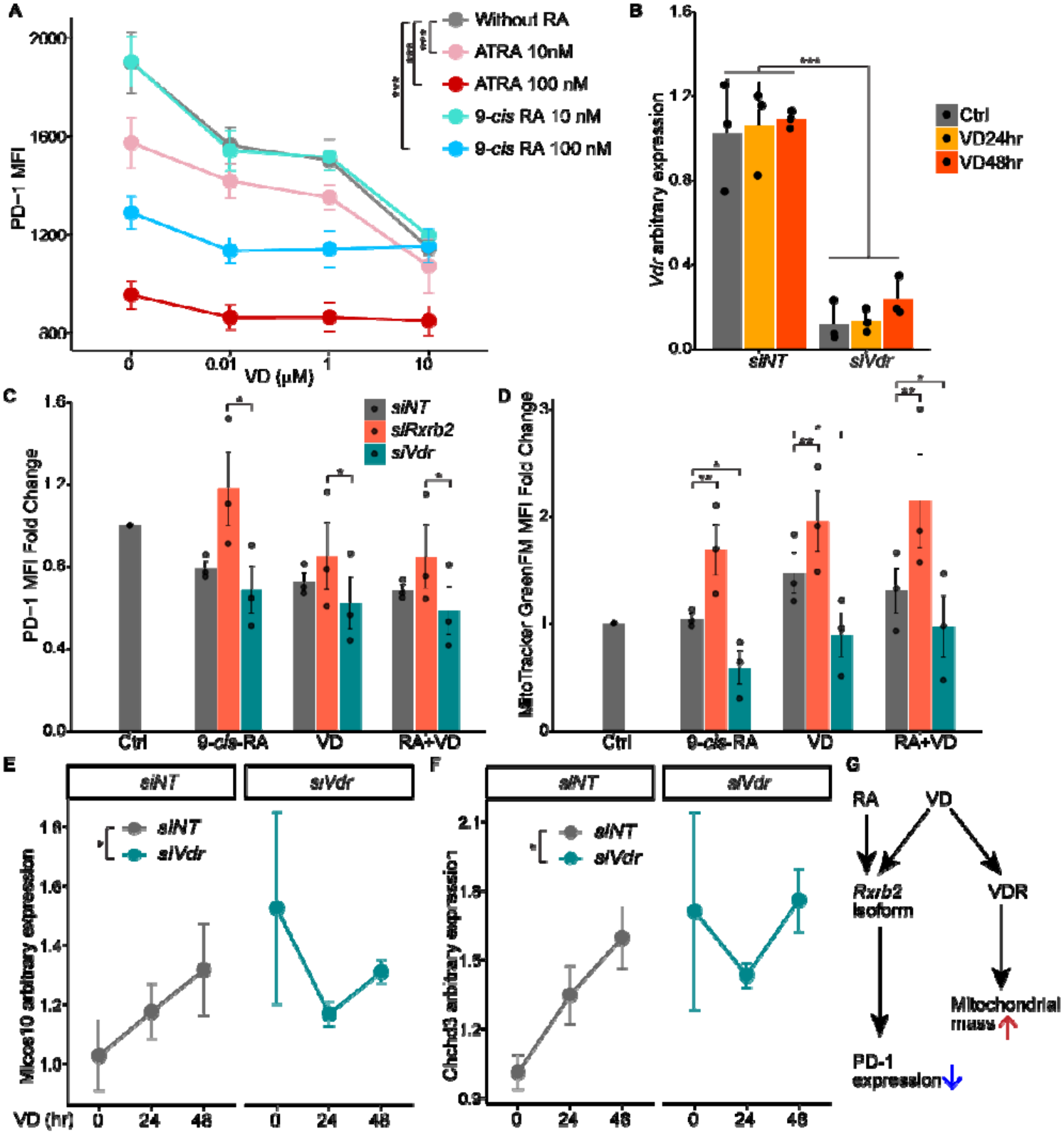
Bifurcated regulation of immune checkpoint suppression and mitochondrial expansion. **(A)** Dose-dependent and synergistic reduction of surface PD-1 expression (mean fluorescence intensity, MFI) in CD8^+^ T cells co-treated with increasing concentrations of active vitamin D (VD; 0, 0.1, 1, 10 μM) and retinoic acid receptor ligands (Control without retinoids, grey; all-*trans* retinoic acid [ATRA] 10 nM, light pink; ATRA 100 nM, dark red; 9-*cis* RA 10 nM, turquoise; 9-*cis* RA 100 nM, blue) under persistent antigen stimulation. Data represent mean ± SEM (*n* = 3 biological replicates; ***: *p* < 0.001 by Satterthwaite’s method using a linear mixed-effects model). **(B)** RT-qPCR analysis validating siRNA-mediated knockdown of *Vdr* (siVdr) compared to non-targeting control (*siNT*) in CD8^+^ T cells across Ctrl, 24 hr VD, and 48 hr VD conditions. Data represent mean ± SD (*n* = 3 biological replicates). **(C)** Assessment of *Rxrb2*- and *Vdr*-dependency on PD-1 downregulation. Relative PD-1 MFI fold-change in CD8^+^ T cells transfected with non-targeting control siRNA (*siNT*, grey), *Rxrb2*-selective siRNA (*siRxrb2*, orange), or *Vdr* siRNA (*siVdr*, teal) across Control (Ctrl), 9-*cis*-RA, VD, and combined RA+VD treatment conditions. Note that *Rxrb2* knockdown selectively restores/blunts PD-1 downregulation, whereas *Vdr* knockdown does not prevent PD-1 reduction. Data represent mean ± SD (*n* = 3 biological replicates). **(D)** Assessment of *Rxrb2*- and *Vdr*-dependency on mitochondrial mass expansion. Relative MitoTracker GreenFM MFI fold-change in CD8^+^ T cells transfected with *siNT* (grey), *siRxrb2* (orange), or *siVdr* (teal) under Ctrl, 9-*cis*-RA, VD, and combined RA+VD conditions. Note that VD-induced mitochondrial expansion is strictly *Vdr*-dependent (abolished by *siVdr*) but independent of *Rxrb2*. Data represent mean ± SD (*n* = 3 biological replicates). **(E, F)** RT-qPCR expression kinetics of MICOS complex structural components *Micos10* (**E**) and *Chchd3* (**F**) in *siNT*- and *siVdr*-transfected CD8^+^ T cells following 24 hr and 48 hr VD exposure. Note the transient suppression of MICOS gene induction upon *siVdr* treatment at 24 hr, with partial kinetic recovery observed by 48 hr. Data represent mean ± SD (*n* = 3 biological replicates; *: *p* < 0.05 by Aligned Ranked Transform ANOVA followed by pairwise post hoc comparison using Holm-Bonferroni adjustment). **(G)** Working model illustrating the proposed bifurcated regulatory mechanism. Active vitamin D (VD) signaling diverges into two functionally distinct downstream branches: (1) induction of the *Rxrb2* isoform, which cooperates with retinoic acid (RA) signaling to drive PD-1 downregulation, and (2) a direct VDR-dependent branch that drives mitochondrial mass expansion.

We then sought to dissect the discrete functional contributions of VDR and the RXRβ isoform switching for T-cell exhaustion and metabolic remodeling, by siRNA-mediated selective knockdown of the *Rxrb2* isoform (*siRxrb2*). RT-qPCR validated robust knockdown efficiency of *Vdr* across baseline, 24-hour, and 48-hour, without being affected by VD treatment conditions (**Fig. 6B**). As expected, PD-1 downregulation by either 9-*cis*-RA, VD, or their combination was restored by depletion of *Rxrb2* (**Fig. 6C**). However, surprisingly, whole *Vdr* knockdown (*siVdr*) failed to prevent PD-1 reduction (**Fig. 6C**). In contrast, assessment of mitochondrial mass revealed a fundamentally different regulatory architecture. Vitamin D treatment induced robust expansion of the mitochondrial compartment, as measured by MitoTracker Green fluorescence, and this effect was not impaired following *Rxrb2* knockdown (**Fig. 6D**). Conversely, depletion of *Vdr* almost completely abolished mitochondrial expansion under both vitamin D alone and combined RA+VD treatment conditions (**Fig. 6D**). These results demonstrate a functional bifurcation wherein the checkpoint-regulatory arm of the RA/VD response is primarily mediated through the RXRβ2-dependent pathway, whereas mitochondrial remodeling is strictly dependent upon VDR signaling but largely independent of RXRβ2-mediated regulation.

To elucidate the molecular mechanism underlying VDR-dependent mitochondrial remodeling, we evaluated the induction kinetics of factors associated with the mitochondrial inner membrane structure. Analysis of the core components of the mitochondrial contact site and cristae organizing system (MICOS) complex, key regulators of mitochondrial cristae architecture and ultrastructural integrity (8), revealed that active vitamin D treatment increased transcript abundances of *Micos10* and *Chchd3* (**Fig. 6E, F, and table S1**). Knockdown of *Vdr* transiently blunted the induction of both MICOS structural genes at 24 hours post-treatment, with partial kinetic recovery observed by 48 hours (**Fig. 6E and F**). These kinetics indicate that VDR functions primarily as an early initiator of mitochondrial remodeling programs rather than as the sole determinant of their long-term maintenance. Unexpectedly, despite the potential direct association of Vdr with *Rxrb* locus (**Fig. 5A**), *Vdr* silencing did not abolish the *Rxrb2* isoform switch induced by VD treatment (**sfig.6**), suggesting that additional VDR-independent regulatory mechanisms contribute to *Rxrb2* induction.

Collectively, these findings support a model in which vitamin D signaling engages mechanistically bifurcated downstream pathways during T-cell exhaustion (**Fig. 6G**). One branch operates through VDR-dependent mitochondrial reprogramming and structural expansion of the mitochondrial network, potentially enhancing cellular bioenergetic capacity and resilience. The second branch is mediated through VD-induced indirect generation of the RXRβ2 isoform, which amplifies the immune checkpoint suppressing effects when retinoids are added. Thus, direct transcriptional actions of VDR and indirect isoform-specific functions of RXRβ cooperate to coordinate complementary aspects of T-cell rejuvenation, uncoupling metabolic enhancement from checkpoint regulation while collectively promoting a less exhausted cellular state.

## Discussion

A central finding of this study is that alternative splicing defines a regulatory dimension of CD8^+^ T-cell exhaustion that has been largely inaccessible through conventional differential-expression analyses. T-cell exhaustion has been generally viewed through the framework of transcriptional and epigenetic reprogramming, where chronic antigen stimulation progressively reshapes gene-expression networks that ultimately constrain effector function (1, 2, 41). In contrast, our findings identify widespread isoform remodeling occurring across transcription factors and splicing regulators, indicating that alternative splicing is an additional and previously underappreciated regulatory layer governing T-cell exhaustion. Generally, cellular state transitions are controlled by which isoforms are expressed, not only by to what extent genes are expressed. This has been recently recognized in various fates of T cell differentiation (42–45), supporting that alternative splicing represents a fundamental mechanism in exhaustion as well rather than a secondary consequence of cellular phenotypic changes.

Our findings further indicate that mitochondrial adaptation during exhaustion may be organized by both gene induction and isoform switching. Mitochondrial dysfunction has been widely recognized as a hallmark of exhausted T cells (3–6), for which regulatory mechanisms have predominantly been interpreted through transcriptional control, metabolic pathways, or organelle biogenesis (10, 11). On the other hand, we regard the elevated respiratory capacity when suppressing exhaustion as a consequence of mitochondrial architecture optimization rather than simply increasing organelle abundance. Moreover, while ultrastructural remodeling of cristae is associated with the increased expression of a few MICOS-associated factors, a number of genes encoding matrix and inner membrane proteins are alternatively spliced. These findings further support the hypothesis that T cells fine-tune mitochondrial efficiency by both quantity and quality of mitochondrial components.

Another intriguing observation was the conservation and diversification of splicing signatures across different biological contexts. On one hand, suppression of exhaustion via VD or NFAT5 KO preferentially affected genes encoding mitochondrial matrix-localized proteins via alternative splicing. On the other hand, physiological aging and exhaustion *in vitro* or *in vivo* primarily altered splicing isoforms of membrane proteins. These observations suggest that exhaustion-promoting and exhaustion-resistant splicing programs, respectively, gain similar metabolic phenotypes organized around functional mitochondrial modules; however, substantial heterogeneity within each program at the level of individual genes can be explained by distinct upstream molecular drivers, such as isoform switches in transcription and splicing factors. These interpretations are supported by increasing evidence suggesting that T-cell aging and exhaustion share common molecular features, including impaired metabolic fitness and altered differentiation trajectories, despite their diverse stimuli (46–49).

Our results rediscover the intertwingled network of transcription and alternative splicing, the latter of which preferentially targets both transcription factors and splicing factors themselves (50–52). Notably, inferred transcription factor activity of VDR in terms of gene expression changed remarkably little despite substantial phenotypic and metabolic remodeling. Moreover, the overlap between differential expression and differential splicing remained limited. These findings raise the possibility that some transcription factors may exert indirect effects by reshaping isoforms of transcriptional machinery, including spliceosomal composition, in addition to direct effects as master regulators of multiple gene expression. The observation that splicing regulators themselves undergo isoform switching raises the possibility of recursive amplification, which in turn propagates secondary waves of isoform remodeling throughout the transcriptome. Such a mechanism could provide an efficient means of generating broad cellular adaptation from relatively restricted upstream signals.

To move beyond correlative network analyses, we prioritized individual isoform switches and identified *Rxrb* as a representative target, where suppressing exhaustion by vitamin D exposure induced preferential expression of the *Rxrb2* transcript. Although *Vdr* silencing did not abolish *Rxrb2* upregulation, the consistent enrichment of this isoform following VD treatment suggests that *Rxrb2* participates in a broader VD-responsive regulatory network involving additional transcriptional or post-transcriptional mechanisms. Indeed, hundreds of alternative splicing events have been detected following VDR activation, in addition to other possible epigenetic regulations by VDR (53). We therefore view the *Rxrb* switch not as the sole mediator of the observed phenotype but rather as an experimentally tractable example of a broader remodeling program.

The most unexpected finding here was the functional bifurcation downstream of the VDR-RXRβ axis. Selective depletion of *Rxrb2* reversed PD-1 suppression without affecting mitochondrial expansion, whereas *Vdr* depletion exerted the opposite effect. These observations suggest a bifurcated regulatory model in which metabolic adaptation and checkpoint control can be uncoupled downstream of a common environmental signal. Such modularity challenges the current assumption that metabolic dysfunction and checkpoint expression are tightly linked within a unified differentiation process (9, 54, 55). Instead, our data suggest a bifurcated framework in which bioenergetic fitness and checkpoint control are independently modulated, which allows interventions to improve one aspect of T-cell dysfunction without concerning the other.

Several limitations warrant consideration. First, although nuclear-encoded mitochondrial genes emerged as prominent targets among exhaustion-associated alternative splicing, the causal contribution of individual mitochondrial protein isoforms to cristae remodeling remains unresolved. Second, the mechanistic analyses focused on *Rxrb2* as a representative regulatory event and therefore likely captured only a subset of the broader splicing landscape identified in this study. Third, these experiments were performed in an *in vitro* model of persistent stimulation, and future studies will be needed to determine whether similar isoform networks operate in tumor-infiltrating lymphocytes and chronic infection settings *in vivo*. Finally, experimental structural validation will be required to confirm the potentially extended RXRβ2-VDR structure to support a plausible mechanistic framework through diversifying nuclear receptor function between closely related isoforms.

In summary, our study expands current models of understanding T-cell exhaustion beyond conventional transcriptomic analysis and highlights alternative splicing as a fundamental layer of immune cell regulation. Rather than a passive consequence of differentiation, we believe that alternative splicing acts as a dynamic mechanism through which T cells remodel both their metabolic infrastructure and functional identity.

## Data and code availability

Publicly available sequencing data were obtained from NCBI Gene Expression Omnibus (GEO) under accession numbers GSE268071, GSE211014, GSE159795, and GSE209680 (Fig. 3 and Fig. 4). The RNA or DNA sequencing data generated in this study have been deposited in the Gene Expression Omnibus (GEO) under accession numbers GSE355623 and GSE355624, within NCBI BioProject database (accession number: PRJNA1566068). The data remain private during the peer review and may be accessed using the reviewer token provided by GEO. The R pipeline (IsoFoldeR, v1.0.0) used for differential splicing filtering, *in silico* CDS reconstruction, and isoform sequence categorization is publicly available on GitHub [https://github.com/mayumimoriisoform-coder/IsoFoldeR] and archived on Zenodo with doi: 10.5281/zenodo.25082845.

## Acknowledgments

We express our gratitude to Prof. Akio Ohta, Foundation for Biomedical Research and Innovation at Kobe (FBRI), for kindly sharing OT-I transgenic mice originally distributed by the Jackson Laboratory. We thank the Division of Electron Microscopic Study, Center for Anatomical Studies, Graduate School of Medicine, Kyoto University, for technical assistance with electron microscopic analysis. We also acknowledge the Medical Research Support Center (iSAL), Kyoto University Graduate School of Medicine, for flow cytometry acquisition and analysis. RNA sequencing library preparation and sequencing were supported by the Single-cell Genome Information Analysis Core (SignAC) at the Institute for Advanced Study of Human Biology (WPI-ASHBi), Kyoto University. In addition, we extend our sincere thanks to Prof. Fumio Matsuzaki and Dr. Quan Wu, Kyoto University, for valuable scientific discussions and advice throughout this study. This work was supported by Grant-in-Aid for Scientific Research (C) / 22K11745, Grant-in-Aid for Research Activity Start-up / 21K20670, and ISHIZUE 2025 of Kyoto University to M.M. and by Research Support Project for Life Science and Drug Discovery (Basis for Supporting Innovative Drug Discovery and Life Science Research (BINDS)) from AMED under Grant Number JP26ama121021 to T.T. This research was conducted with endowments from Meiji Holdings Co., Ltd. (to Y.N.), Gakken Holdings Co., Ltd. (to Y.N.), and NTT, Inc. (to Y.N.).

## Author contributions

M.M. conceptualized the study, designed and performed most experiments, analyzed data, secured funding, and wrote the manuscript. T.T. conducted DNA- and RNA-sequencing experiments and primary data processing. T.Y. developed and executed the bioinformatic alternative splicing pipeline. Y.N. acquired funding, supervised the overall research project, and edited the manuscript. All authors reviewed and approved the final manuscript.

## Materials and Methods

Key resources for this study are listed in **table S12**.

## Primary T-Cell Isolation and Activation Culture

OT-I transgenic mice were housed in a specific pathogen-free (SPF) facility under a standard 12-hour light/dark cycle at 22–24°C and 40–60% humidity, with free access to standard chow and water. Animal experiments were approved by the Institutional Animal Care and Use Committee. Both male and female mice were used for PD-1 expression, proliferation, and cell cycle analysis.

Primary naïve CD8^+^ T cells were isolated from the spleens and lymph nodes of OT-I transgenic mice using EasySep Mouse CD8+ T Cell Isolation Kit with biotin-conjugated anti-CD44 antibody (2 μg/mL). Purity was assessed by CD4^-^CD8^+^ together with TCRVα2^+^TCRVβ5.1/5.2^+^ staining on flow cytometry to confirm minimal contamination of irrelevant cells. Isolated naïve CD8^+^ T cells were cultured in RPMI-1640 medium supplemented with 10% fetal bovine serum (FBS), 2 mM L-glutamine, 1 mM sodium pyruvate, 10 mM HEPES, 10 μM β-mercaptoethanol, MEM non-essential amino acids, and 100 U/mL penicillin-streptomycin. Charcoal-stripped fetal bovine serum was used instead of normal FBS where retinoic acid derivatives and vitamin D were tested. Accell siRNA Delivery Media supplemented with up to 2.5% FBS was used instead of RPMI-1640 where siRNA was tested. For persistent antigen challenge, T cells were stimulated with specific OVA peptide (OVA_257-264_, 0.1 μg/mL) in the presence of recombinant mouse IL-2 (20 ng/mL) for 2∼4 days.

## Small-Molecule Treatments and Combinatorial Assays

Active vitamin D (1α,25-(OH)_2_D_3_/calcitriol; 0.01 μM to 10 μM in ethanol, standard functional dose 10 μM) was added at the onset of primary T-cell activation. Retinoic acid receptor agonists, including all-*trans* retinoic acid (ATRA; 10∼100 nM in dimethyl sulfoxide) and 9-*cis* retinoic acid (9-*cis* RA; 10∼100 nM in dimethyl sulfoxide), were administered either individually or in combination with active vitamin D as indicated in the experimental timelines.

## Cell Proliferation and Cell Cycle Dynamics Analysis

Primary naïve CD8^+^ T cells were labeled with 5 μM CellTrace Violet (CTV) prior to activation. Proliferation metrics, including Replication Index, Expansion Index, Proliferation Index, and Division Index, were quantified by flow cytometry using FlowJo software (v10.10.2) following 3 days of activation. Subpopulation kinetics were analyzed across gated CD62L/CD25 subsets (CD62L^-^CD25^+^, CD62L^+^CD25^+^, and CD62L^+^CD25^-^) (22). The cell cycle phase distribution (G0/G1, S, G2/M) across successive cellular divisions (Divisions 1–5) was evaluated by 10 μM 5-ethynyl-2’-deoxyuridine (EdU) incorporation for 30 minutes followed by Alexa Fluor 647-conjugated azide and propidium iodide (PI) / RNase A staining, using Click-iT EdU Flow Cytometry Kits.

## Flow Cytometry and Organelle Profiling

Surface expression of immune checkpoints and differentiation markers was evaluated using fluorophore-conjugated antibodies targeting PD-1, CD62L, and CD25. For mitochondrial mass and membrane potential analysis, cells were incubated with MitoTracker Green FM (100 nM) and MitoTracker Red CMXRos (200 nM) for 15 minutes at 37°C in full culture medium. Flow cytometric acquisition was conducted on BD LSRFortessa. Geometrical Mean Fluorescence Intensity (gMFI) values were analyzed by FlowJo software (v10.10.2). Antibodies used are listed in **table S12**.

## In Vitro Target Cell Lysis Cytotoxicity Assay

Antigen-specific cytotoxic competency was measured using OT-I transgenic CD8^+^ T cells co-cultured with 2 × 10^5^ EG7.OVA target cells (ovalbumin-expressing EL4 lymphoma) or parental OVA-negative EL4 control cells. Effector cells were prepared by adding IL-12 (2 ng/mL) and anti-IL4 (20 ng/mL) upon OVA_257-264_ stimulation for 4 days (56). Effector cells and target cells were mixed at the indicated effector-to-target (E:T) ratios (1:1, 5:1, 10:1) in round-bottom 96-well plates for 6 hours at 37°C. Target cell lysis was quantified by flow cytometric fluorescent target cell clearance according to standard protocols (18).

## In Vivo Tumor-Killing Assay (Adoptive T-Cell Transfer)

To evaluate the *in vivo* anti-tumor efficacy of active vitamin D–pre-treated CD8^+^ T cells, wild-type Ly5.1 recipient mice were subcutaneously (s.c.) inoculated with 3 × 10^6^ EG7.OVA cells. Simultaneously, mice received an intravenous (i.v.) adoptive transfer of 0.5 × 10^6^ of either control-treated OT-I CD8 T cells (OT-I Ctrl), active vitamin D–pre-treated OT-I CD8^+^ T cells (OT-I +VD), or no T cells (No T cell) as a baseline tumor growth control (*n* = 3 mice per group). Tumor growth was monitored, and tumor dimensions were measured using digital calipers until 2 weeks post-transfer. Tumor volume (mm^3^) was calculated using the standard formula: Volume = (length × width^2^) / 2. Statistical differences between groups were assessed using one-way ANOVA.

## Transmission Electron Microscopy (TEM)

Control and active Vitamin D-treated CD8^+^ T cells were fixed in 2.5% glutaraldehyde, 3.2% paraformaldehyde in 0.1 M phosphate buffer (pH 7.2) at 4°C overnight. Cell pellets were embedded in agar and stained with reduced osmium method, dehydrated through a graded ethanol series, and embedded in Epon resin. Ultrathin sections (70 nm) were stained with uranyl acetate and lead citrate and imaged on JEM-1400Flash (JEOL). Contrasts were adjusted equally among different images, using ImageJ (1.54g).

## Bioenergetic Profiling via Seahorse XF Mito Stress Test

Oxygen Consumption Rate (OCR) was measured using a Seahorse XFe96 Extracellular Flux Analyzer. T cells (1 × 10^5^ cells/well) after 3 days of activation with OVA peptide were attached to CELL-TAK-coated Seahorse plates in unbuffered XF RPMI medium supplemented with 10 mM glucose, 1 mM pyruvate, and 2 mM L-glutamine. Baseline OCR was measured followed by sequential injections of oligomycin (1.5 μM), FCCP (1.0 μM), and rotenone/antimycin A (0.5 μM). Basal respiration, maximal respiration, non-mitochondrial oxygen consumption, and spare respiratory capacity were calculated according to the manufacturer’s algorithms, using Wave software.

## Mitochondrial DNA (mtDNA) Quantification by qPCR and EM-Seq

Total genomic DNA from 3 male mice-derived CD8^+^ T cells with or without VD treatment was extracted using the DNeasy Blood & Tissue Kit. Relative mtDNA copy number was measured by quantitative PCR using primers specific for a mitochondrial gene (*mt-ND1*), normalized against nuclear genomic loci (*H1*). To obtain unbiased methylome/coverage quantification, Enzymatic Methyl-sequencing (EM-seq) libraries were prepared and sequenced. The mtDNA copy number was calculated by taking the total read coverage across all mitochondrial cytosines (ChrM: CHH + CHG + CpG) normalized to the total cytosine coverage across the nuclear reference genome (Ref: CHH + CHG + CpG).

## RNA Isolation, RT-qPCR, Semi-Quantitative RT-PCR, and ddPCR

Total RNA was extracted using TRIzol Reagent and Direct-zol RNA Miniprep (Zymo) and reverse-transcribed using High Capacity cDNA Reverse Transcription Kit or High-Capacity RNA-to-cDNA Kit. Quantitative real-time PCR (RT-qPCR) was performed on a StepOnePlus Real-Time PCR System using THUNDERBIRD Next SYBR qPCR Mix. Target gene transcript levels (*Micos10*, *Chchd3*, *Vdr*) were normalized to *Actb* using the 2^-ΔΔCT^ method.

To confirm selective expression of *Rxrb1* isoform where standard qPCR primers suffered steric/target overlap interference, semi-quantitative RT-PCR was performed using isoform-specific junction primers. Amplicons corresponding to *Rxrb1* (300 bp) and *Rxrb2* (176 bp) were resolved on 2% agarose gels and visualized under UV illumination. Isoform inclusion ratios for validation genes (*Rxrb*, *Snrp70*, *Matk*, *Akap9*, *Wsb1*, *Csnk1g1*, *Slc38a9*) were quantified using digital droplet PCR (ddPCR) or isoform-specific RT-qPCR primers. The primers and probes are listed in **table S12**.

## siRNA Transfection and Functional Knockdown

Primary T cells were transfected with Accell siRNA targeting whole *Vdr* (*siVdr*), the specific exon-exon junction of *Rxrb2* (*siRxrb2*), or non-targeting control siRNA (*siNT*) at 1 μM, according to the manufacturer’s instructions. Transfection efficiency was confirmed by Accell Green Non-targeting siRNA incorporation assessed by flow cytometry.

## RNA-Sequencing and Differential Expression Analysis

Total RNA was extracted from male mice-derived CD8^+^ T cells with or without VD treatment (3 biological replicates). And the quality was assessed on an Agilent 4200 TapeStation System (RIN > 8.0). Poly(A)-selected RNA-seq libraries were constructed using NEBNext Poly(A) mRNA Magnetic Isolation Module (Cat# E7490) and NEBNext Ultra II Directional RNA Library Prep Kit (Cat # E7760). Sequencing was performed on an Illumina NovaSeq 6000 platform in 151 bp paired-end mode. Adapter sequences and low-quality bases were trimmed from the raw reads using cutadapt v4.1. The trimmed reads were mapped to mouse reference genome sequences (mm10) using STAR v2.7.10a with the GENCODE (gencode.vM23.primary_assembly) gtf file. Differential gene expression analysis was conducted using DESeq2 (v1.34.0). Differentially expressed genes (DEGs) were defined by padj < 0.1. Gene set enrichment analysis (GSEA) was performed using custom exhaustion and differentiation gene signatures. Pathway enrichment was performed by ReactomePA (57). Mitochondrial sublocalization and associated pathways of nuclear-encoded gene products were analyzed using MitoCarta3.0 database (58). Protein activity of transcription factors was inferred from gene expression matrices using VIPER (Virtual Inference of Protein-activity by Enriched Regulon) (59). DoRothEA regulons were applied, and hierarchical clustering heatmaps were generated to detect regulon activity shifts.

## Alternative Splicing Analysis and Non-Linear Modeling

Alternative splicing (AS) modalities (skipped exons (SES), alternative first exons (AFE), alternative last exons (ALE), mutually exclusive exons (MXE), alternative 5’ splice sites (A5SS), and alternative 3’ splice sites (A3SS)) for the RNA-seq dataset obtained in this study were quantified using percent spliced-in (PSI) values, as previously described (60). For public RNA-seq datasets spanning precursor vs. terminal CD8^+^ T-cell exhaustion (T_ex_ - T_pex_), terminal exhaustion vs. effector T cells (T_ex_ - T_eff_), physiological T-cell aging (Aged - Young), and NFAT5-deficient tumor-infiltrating lymphocytes (NFAT5KO - WT), HISAT2 v2.2.2 was used for alignment, followed by rMATS (v4.3.0) analysis to detect differences in A5SS, A3SS, MXE, and SES.

Exon inclusion levels (Percent Spliced-In, ψ) and differential inclusion shifts (Δψ = ψ_VD_ - ψ_Ctrl_) were calculated. Log-odds ratios (Δlogit) based on ψ and fitting curves were calculated by another original R code, and the false discovery rates were calculated using limma (fdr_limma). According to Equations 1 and 2 of a reported scaling law for splicing (61), exon inclusion is modeled as competing kinetic processes governed by splice-site rates k and k_0_. When a mutation or condition change alters relative splicing kinetics by a factor of δ = Δ ln(k/k_0_), a non-linear model is adopted as:

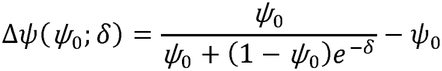

with parameter estimation yielding delta_hat = 3.24.

## Isoform Functional Prioritization Pipeline

Differentially spliced transcription factor isoforms were systematically annotated:

1. **Coding potential:** Transcripts were translated into amino acids *in silico* using UCSC mm39 genome (mm10 mapping was shifted if needed), and then categorized into both protein-coding, non-coding, or premature termination codon (PTC / truncated, <50% protein length, often resulting in nonsense-mediated decay (NMD) of the RNA product).
2. **Domain mapping:** InterProScan (28, 29) including Pfam and PANTHER databases mapped domain gains/losses across translated isoform pairs.
3. **Subcellular localization:** DeepLoc 2.1 (30) was utilized to predict subcellular localization probabilities for translated protein isoforms. MoLoTool (31) motif analysis identified candidate VDR binding motifs at the *Rxrb* locus. Public VDR ChIP-seq profiles were downloaded from ChIP-Atlas (32). Interaction networks among transcription factors were constructed and visualized in Cytoscape [https://web.cytoscape.org/], with edge weights mapped to ChIP-Atlas *q*-value scores.

## AlphaFold Structural Protein Modeling

Three-dimensional protein structures of RXRβ monomer variants (RXRβ1 and RXRβ2) were derived from AlphaFold2-predicted structure database (AFDB) (36), with structural confidence evaluated by per-residue pLDDT scores. Heterodimeric complex assembly between VDR and RXRβ variants (Rxrb1 + Vdr and Rxrb2 + Vdr) was modeled using AlphaFold3 (62). Interface confidence was quantified using interface predicted TM-scores (ipTM) and Predicted Aligned Error (PAE) matrices.

## Statistical Analysis

Statistical testing was performed using R. Continuous variables were evaluated using two-tailed paired or unpaired Welch’s *t*-tests for two-group comparisons. Multi-group and multi-factorial dynamics were assessed by one-way or two-way analysis of variance (ANOVA) followed by Tukey’s or Sidak’s post-hoc multiple comparison tests, unless otherwise stated. High-dimensional flow cytometry synergy across dose matrices was analyzed using Satterthwaite’s method via linear mixed-effects models. Statistical significance was defined as *p* < 0.05 (*: *p* < 0.05, **: *p* < 0.01, ***: *p* < 0.001).

## Supplementary Figures

**Figure S1.**
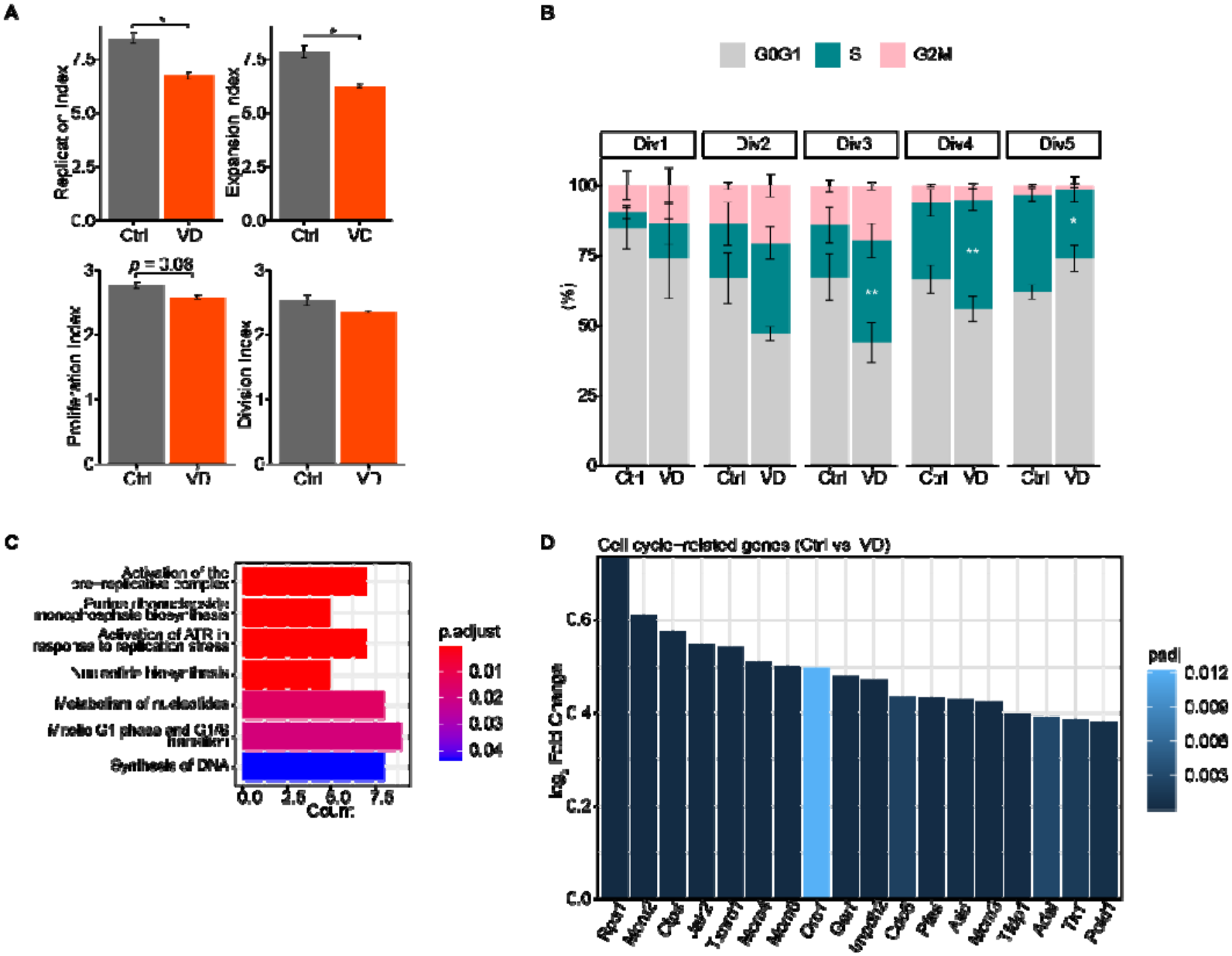
CD8^+^ T cell proliferation kinetics and S-phase cell cycle extension by active vitamin D during persistent activation. **(A)** Quantitative analysis of flow cytometric CellTrace Violet (CTV) proliferation parameters—including Replication Index, Expansion Index, Proliferation Index, and Division Index—in control (Ctrl, grey) and active vitamin D-treated (VD, orange) CD8^+^ T cells following 3 days of persistent antigen stimulation. Data represent mean ± SEM (*n* = 3 independent experiments; *: *p* < 0.05 by paired Welch’s *t*-test). **(B)** Proportion of CD8^+^ T cells in G0/G1 (grey), S (teal), and G2/M (pink) cell cycle phases tracked across individual cellular divisions (Divisions #1–5) in Ctrl and VD-treated conditions. Note the statistically significant accumulation and extension in S phase within VD-treated T cells at later divisions. Data represent mean ± SD (*n* = 3 independent experiments; *: *p* < 0.05, **: *p* < 0.01 for S-phase enrichment by paired Welch’s *t*-test). **(C)** Pathway enrichment analysis of differentially expressed genes involved in cell cycle progression, DNA synthesis, and replication stress pathways (including activation of the pre-replicative complex, ATR-mediated replication stress response, and nucleotide metabolism) in VD-treated CD8^+^ T cells. Bar length denotes enriched gene count; bar color reflects adjusted *p*-value (p.adjust). **(D)** Log_2_ fold change of cell cycle-related genes comparing control versus VD-treated CD8^+^ T cells. Bar fill color represents adjusted *p*-value (padj). Data shown in panels A and B were obtained from male mice; comparable responses were independently observed in female mice (*n* = 3).

**Figure S2.**
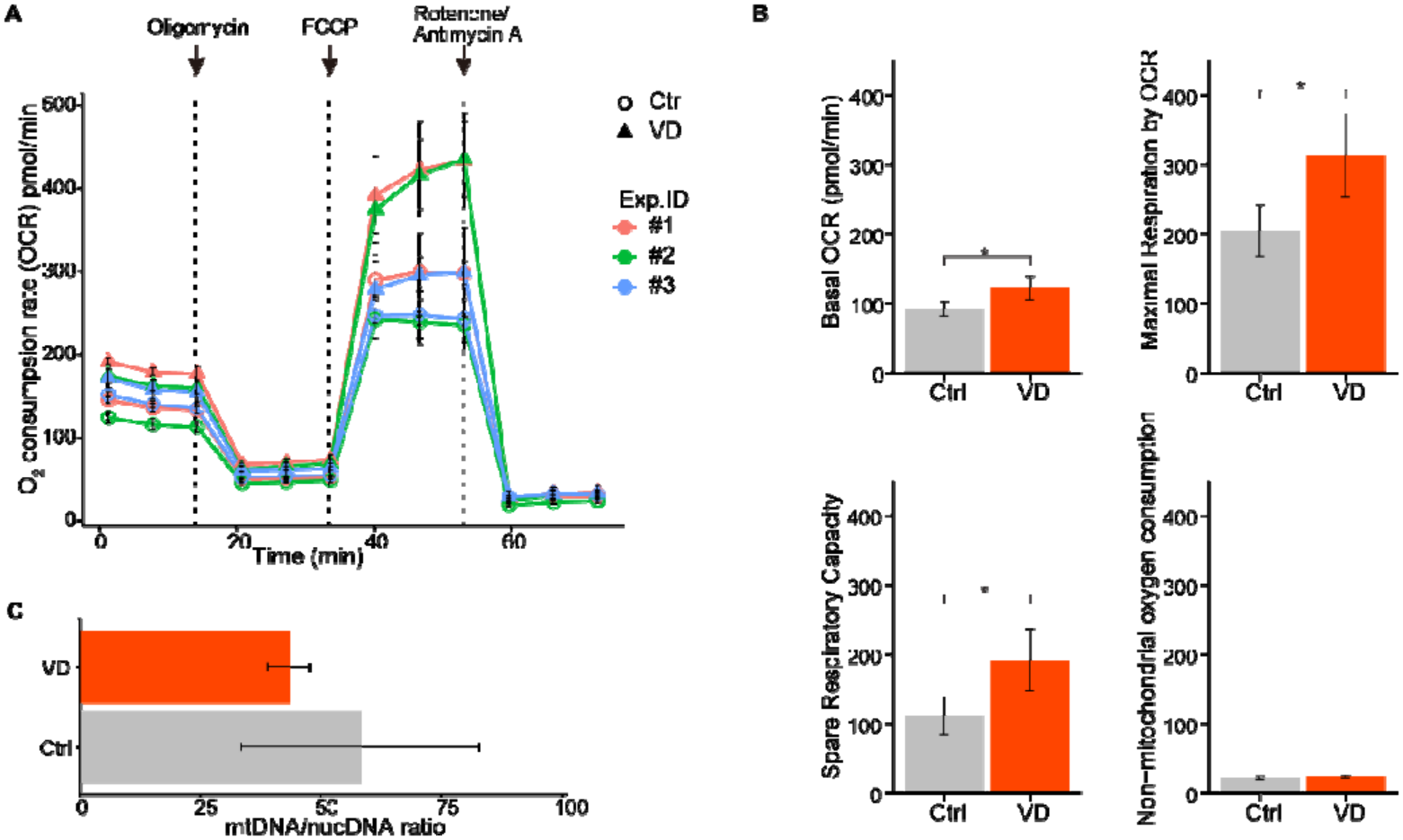
Reproducibility of boosting mitochondrial respiratory capacity and spare respiratory capacity by VD without increasing mtDNA copy number. **(A)** Individual oxygen consumption rate (OCR) profiles from three independent Seahorse XF Mito Stress Test experiments (Exp. ID #1 [red], #2 [green], #3 [blue]) comparing control (Ctrl, open circles) and active vitamin D-treated (VD, filled triangles) CD8^+^ T cells under persistent antigen stimulation. Vertical dashed lines denote sequential injections of Oligomycin (1.5 μM), FCCP (1.0 μM), and Rotenone/Antimycin A (0.5 μM). **(B)** Quantitative evaluation of fundamental respiratory parameters derived from Seahorse profiles in (A) and Fig. 2C, including basal OCR, maximal respiration, spare respiratory capacity, and non-mitochondrial oxygen consumption. Data represent mean ± SD (*n* = 4 independent experiments; *: *p* < 0.05 by paired Welch’s *t*-test). **(C)** Quantitative PCR (qPCR) analysis of the mitochondrial DNA to nuclear DNA ratio (mtDNA/nucDNA) in Ctrl and VD-treated T cells. Data represent mean ± SD (*n* = 3 biological replicates; n.s., non-significant by paired Welch’s *t*-test).

**Figure S3.**
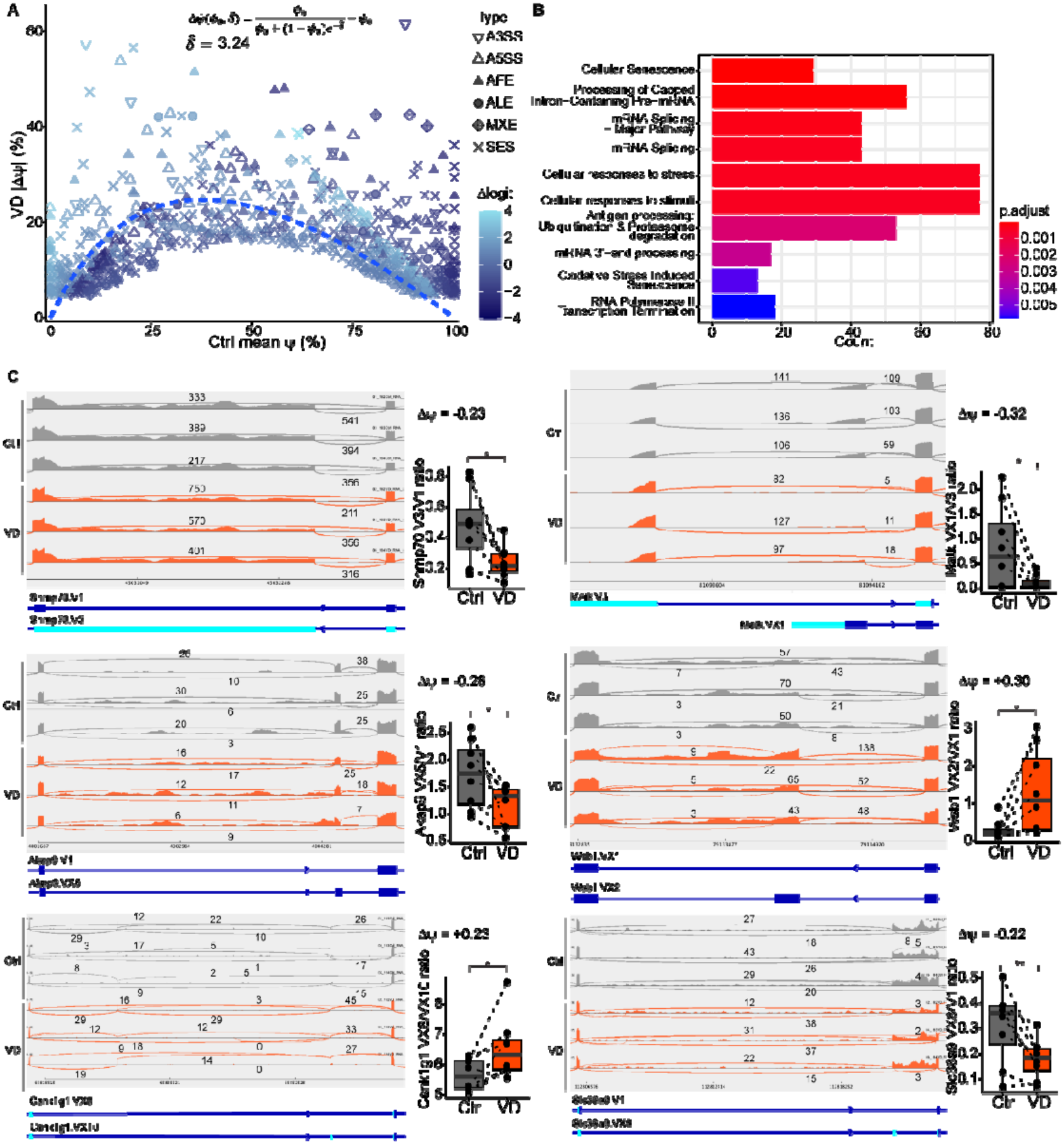
Global alternative splicing model and splice junction validation for candidate target genes downstream of VDR activation. **(A)** Global distribution of alternative splicing events induced by VD treatment in CD8^+^ T cells. Scatter plot displays the magnitude of splicing changes (|Δψ|, absolute changes in Percent Spliced In) as a function of mean control inclusion levels (Ctrl mean ψ). Events are categorized by alternative splicing type (A3SS, alternative 3’ splice site; A5SS, alternative 5’ splice site; AFE, alternative first exon; ALE, alternative last exon; MXE, mutually exclusive exons; SES, skipped exon) and color-coded by change in log-odds ratio (Δlogit). The dashed curve represents the fitted nonlinear shift function Δψ(ψ_0_; δ) with the estimated parameter delta_hat = 3.24. **(B)** Pathway enrichment analysis of alternatively spliced genes involved in cellular senescence, mRNA splicing, and pre-mRNA processing in VD-treated CD8^+^ T cells. The bar length denotes the enriched gene count, and the bar color reflects the adjusted *p*-value (p.adjust). **(C)** Representative RNA-seq Sashimi plots (left tracks), calculated Δψ value (right top), and validation by digital droplet PCR (ddPCR) or qPCR (right box plots) illustrating VD-induced alternative splicing shifts across key regulatory and metabolic target genes in control (Ctrl, grey) versus VD-treated (orange) CD8^+^ T cells: ***Snrnp70*:** Splice junction coverage across *Snrnp70.V1* and *Snrnp70.V3* transcripts, with quantification by ddPCR showing a significant reduction in the *Snrnp70* V3/V1 isoform ratio. ***Matk*:** Junction reads spanning *Matk.V*3 and *Matk.VX1* variants, showing downregulation of the *Matk* VX1/V3 ratio. ***Akap9*:** Junction coverage across *Akap9.V1* and *Akap9.VX5* transcripts, indicating a reduced *Akap9* VX5/V1 ratio. ***Wsb1*:** Junction reads across *Wsb1.VX1* and *Wsb1.VX2* variants, demonstrating a significant elevation of the *Wsb1* VX2/VX1 ratio. ***Csnk1g1*:** Junction coverage across *Csnk1g1.VX8* and *Csnk1g1.VX10* transcripts, showing an increased *Csnk1g1* vX8/VX10 ratio. ***Slc38a9*:** Junction reads spanning *Slc38a9.V1* and *Slc38a9.VX8* variants confirmed the significant suppression of the *Slc38a9* VX8/V1 ratio. Numbers above Sashimi plot arcs denote raw junction-spanning read counts. The reference genome in light blue indicates non-coding regions (5’ UTR, 3’UTR, or nonsense-mediated decay (NMD)). Box plots display median and interquartile range, with connected dashed lines representing paired independent experimental replicates (*n* = 8 biologically independent replicates; *: *p* < 0.05, **: *p* < 0.01 by paired Welch’s *t*-test).

**Figure S4.**
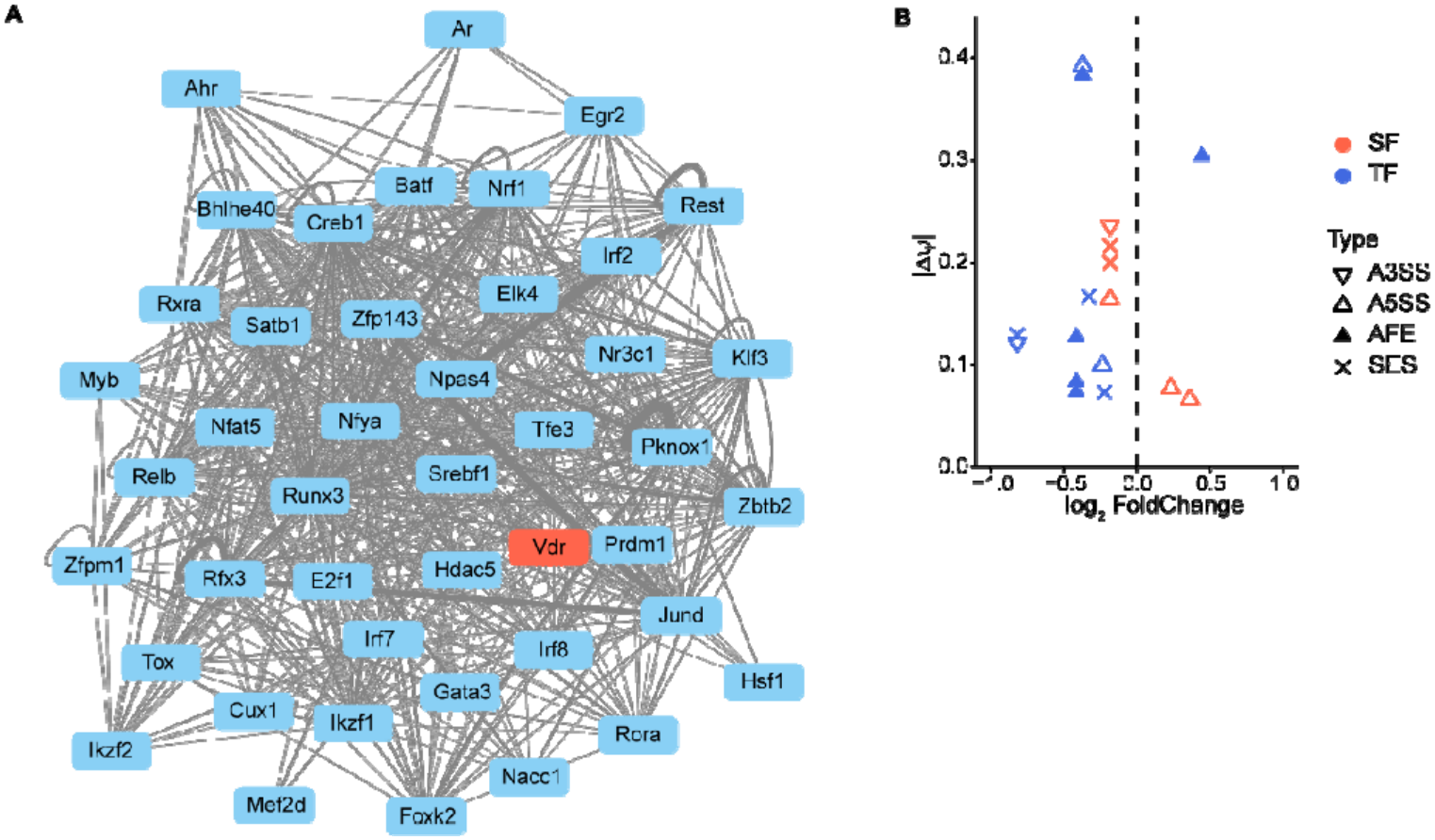
Genomic VDR binding interaction network and uncoupling of alternative splicing magnitude from transcript fold change. **(A)** Network visualization generated in Cytoscape mapping genomic binding interactions among master transcription factors downstream of VDR signaling. Blue nodes represent key transcription factors (*Runx3*, *Prdm1*, *Batf*, *Satb1*, *Gata3*, *E2f1*, *Tox*, *Irf7*, *Ahr*, etc.), with the central *Vdr* node highlighted in red. Connecting edge line widths correlate directly with ChIP-Atlas *q*-value confidence scores, reflecting genomic binding strength and interaction density across regulatory loci. **(B)** Scatter plot comparing alternative splicing magnitude (|Δψ|, absolute changes in percent spliced in) against differential gene expression (log_2_ fold change) for transcription factors (TFs, blue symbols) and splicing factors (SFs, orange symbols) in active vitamin D-treated versus control CD8^+^ T cells. Vertical dashed line denotes zero fold change in gene expression (log_2_ fold change = 0). Point shapes represent specific alternative splicing modalities: A3SS (alternative 3’ splice site, inverted triangle), A5SS (alternative 5’ splice site, open triangle), AFE (alternative first exon, filled triangle), and SES (skipped exon, cross). Note that major alternative splicing shifts occur across factors with minor or negative transcript fold changes, demonstrating that VD-mediated splicing reprogramming operates independently of gross changes in target gene transcript abundance.

**Figure S5.**
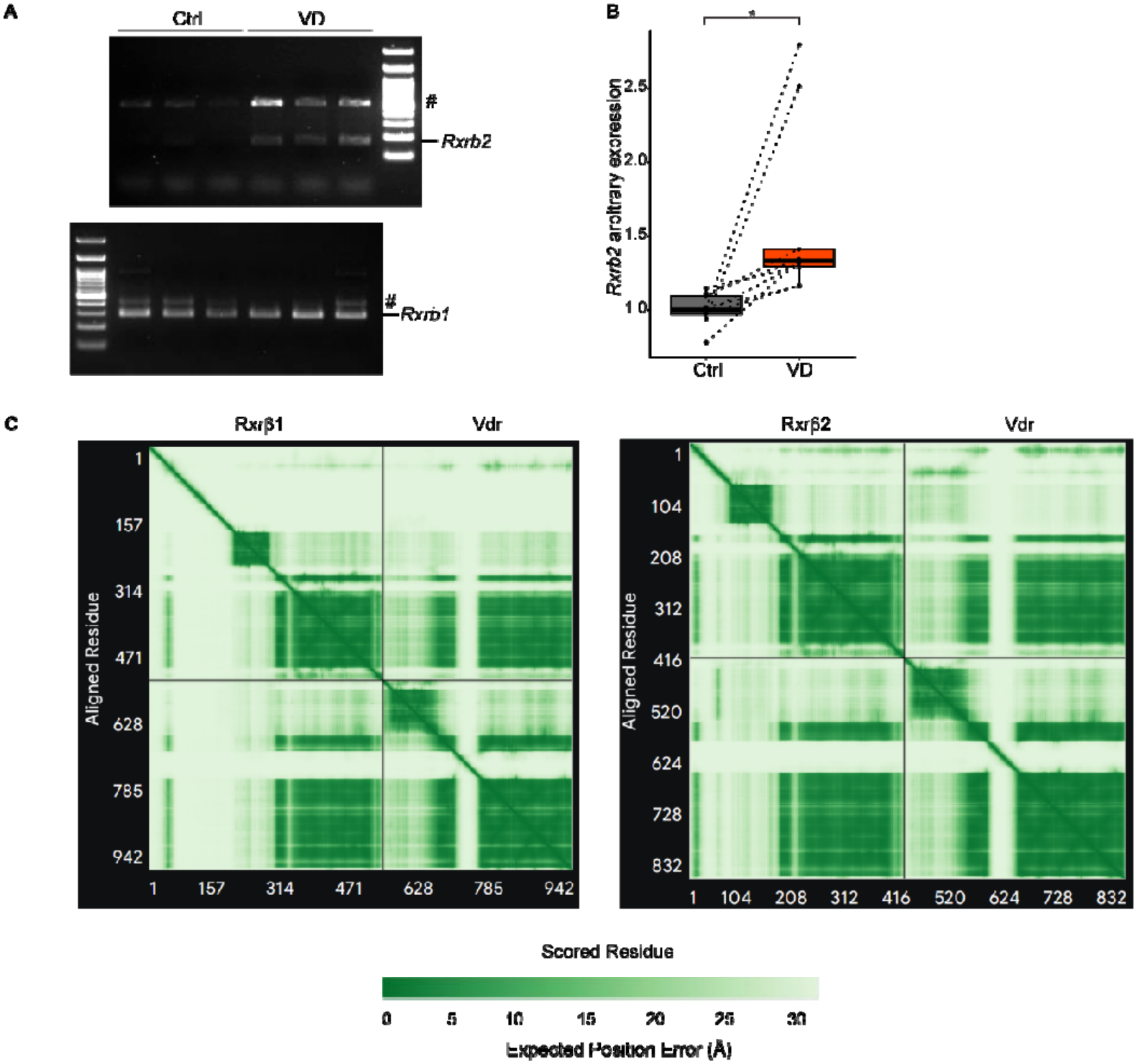
Orthogonal validation of *Rxrb2* transcript induction and AlphaFold-Multimer structural confidence metrics for VDR–RXRβ heterodimers. **(A)** Semi-quantitative RT-PCR agarose gel analysis validating selective induction of the *Rxrb2* transcript variant (top gel, 176 bp) relative to stable canonical *Rxrb1* expression (bottom gel, 300 bp) in control (Ctrl) versus active vitamin D-treated (VD) CD8^+^ T cells (*n* = 3 independent biological replicates). DNA ladder molecular weight markers are shown on the right. #: non-specific bands. **(B)** RT-qPCR quantification of arbitrary *Rxrb2* transcript expression in Ctrl versus VD-treated CD8^+^ T cells using an independent second set of isoform-specific primers, providing orthogonal validation for main Figure 5C. Connected dashed lines represent paired independent experimental replicates (*n* =9; box plot displays median and interquartile range; *: *p* < 0.05 by paired Welch’s *t*-test). **(C)** Predicted Aligned Error (PAE) matrices from AlphaFold-Multimer predictions corresponding to the heterodimeric complexes in main Figure 5E. Left: RXRβ1 + Vdr complex (aligned/scored residues 1–942). Right: RXRβ2 + Vdr complex (aligned/scored residues 1–832). The axes display aligned versus scored residue positions across both chains. The color scale denotes Expected Position Error (Å), where dark green shades (0 Å) reflect high confidence in the domain-domain orientations and inter-chain complex interface positions. Single-chain monomer PAE plots for main Figure 5D are publicly available in the AlphaFold Protein Structure Database (AF2).

**Figure S6.**
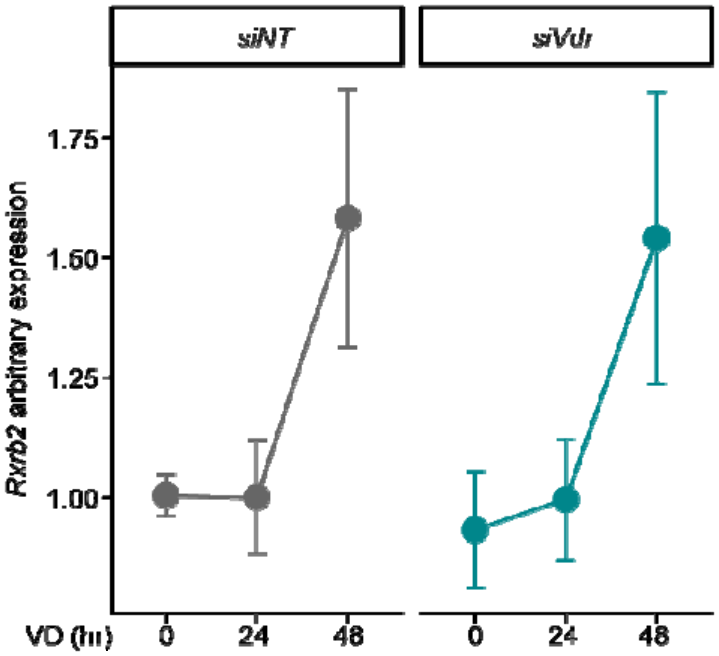
Indirect regulation of *Rxrb* isoform switch by vitamin D. RT-qPCR analysis for quantification of arbitrary *Rxrb2* transcript expression when siRNA-mediated knockdown of *Vdr* (*siVdr*) was compared to non-targeting control (*siNT*) in CD8^+^ T cells under Ctrl, 24-hr VD, and 48-hr VD conditions. Data represent mean ± SD (*n* = 3 biological replicates from 2 independent experiments).

